# scTNT: self-supervised forecasting of single-cell state sequences for clonal fate prediction

**DOI:** 10.64898/2026.11.30.770131

**Authors:** Wenjie Fan, Antonio Orvieto, Manfred Claassen

## Abstract

Differentiation and reprogramming happen within individual cells, each passing through a sequence of states before commitment. Single-cell RNA sequencing is destructive, so methods predict fate from population snapshots, treating cells in the same measured state as interchangeable. Lineage tracing shows that clonally related cells share fate beyond what their transcriptomes explain. Whether a model can read this heritable information from a cell’s earlier clonemates remains unclear. Here we present scTNT, a self-supervised dynamical model that forecasts a cell’s future state from that cell and a reconstructed history of earlier clonemates. Trained without fate labels on monocyte–neutrophil bifurcation and fibroblast reprogramming, scTNT predicts held-out clonal fate from single early cells more accurately than population methods. Conditioning on earlier clonemates improves the forecast further, with larger gains where more history is available. Modelling a single cell’s future state can thus predict fate better than modelling how the population around it flows.

---

Predicting and ultimately understanding cell fate decisions is of great interest when investigating bifurcating dynamic processes such as haematopoiesis and direct reprogramming [1, 2]. In such processes each cell reaches its fate, i.e. terminal cell state, through a sequence of transcriptional states [3–5], and its fate bias, the preference to reach a specific fate, is shared among the cells of a clone rather than uniform across the population [1, 2, 6]. Single-cell RNA sequencing (scRNA-seq) is the standard readout of those states [7–10], but is destructive, returning cell state snapshots of a population at a handful of timepoints rather than following any cell forward in time. Predicting fate from such snapshots with a model of single-cell dynamics therefore requires recovering the temporal structure these data lack [11].

Many methods recover this structure from transcriptomes alone. Trajectory inference reconstructs the topology of that structure and orders cells along a pseudotemporal axis [12, 13]. Subsequently, fate itself has been predicted in two ways, differing in whether a cell absent from the fit can be scored. Transductive methods treat the observed cells as a fixed set: Waddington-OT (WOT) couples cells across consecutive snapshots at minimum cost [14], and population balance analysis (PBA) reads fate as the chance of reaching a terminal state on a cell graph [11]. Palantir likewise assigns each cell a probability of differentiating into each terminal state, oriented by a pseudotime ordering [15]. Inductive methods instead learn how to move a population between snapshots. PRESCIENT models this as diffusion down a learned potential [16], and scNODE as an unconstrained neural vector field in a variational autoencoder latent space [17]. In every case the temporal link between cells is inferred from expression rather than measured, and the object modelled is the population rather than the cell.

Some approaches ground that link in experimental evidence beyond similarity of expression profiles. RNA velocity estimates the time derivative of expression state for each cell from its unspliced and spliced transcripts [18, 19]. It informs local state transitions, so fate must be derived from it indirectly, as CellRank does by combining these directions with trajectory inference to predict fate probabilities [20]. Live-seq enables extraction of cytoplasm while preserving the cell’s viability, so the same cell can be followed to its outcome and profiled again [21]. Extraction proceeds at four to five cells per hour, and the authors note that scalability remains limited. At scale, the antecedent–descendant relationship must therefore still be established among different cells. Lineage tracing achieves this goal by tagging cells with a barcode their descendants inherit, so a clone’s outcome can be read by profiling its members at successive stages [1, 2].

Lineage tracing shows that a cell’s measured state is an incomplete description of its fate. Sister cells resemble one another in fate more than cells with similar transcriptomes do, implicating heritable properties that a cell’s own transcriptome does not reveal [1]. Clonemates that precede a cell may manifest this heritable information in their transcriptomes, and whether a model can read that information from them remains unclear.

Cell fate prediction methods built on lineage tracing exploit the clonal relations between cells in different ways. CoSpar infers a transition map from observed early states to later ones [22], so it is transductive: scoring a cell it has not seen means re-solving the transition map with that cell included. Deep Lineage and DestinyNet both predict fate, and are designed to learn from fate labels. The first reads a clone’s cells across collection days with a recurrent classifier trained on cell-type labels [23]. The second aggregates, at inference, the relations it predicts between a query cell and every mature cell of known fate in a reference set [24]. These approaches model fate with respect to a predefined set of mature cell states. In particular, none forecasts a distribution over a cell’s future states from that cell alone and without fate labels. Such states need not, in principle, correspond to any predefined fate.

Here we present scTNT (single-cell Transformer-iN-Transformer), a self-supervised dynamical model that forecasts a cell’s future state (Fig. 1). We use one input format: a pseudotime-ordered sequence of cells standing in for one cell’s trajectory, sampled within a lineage-traced clone or, where no barcode exists, from a velocity-derived Markov chain. A causal transformer reads a context of these cells in the latent space of a frozen single-cell autoencoder [25]. Trained to predict the state of a cell later in the sequence, without fate labels, scTNT returns a distribution over that future state in one forward pass. Because the transformer sees only per-cell embeddings, the encoder is interchangeable: here we use a reduced scGPT architecture [26] pretrained per dataset, and the same interface accepts a full pretrained model.

**Fig. 1:**
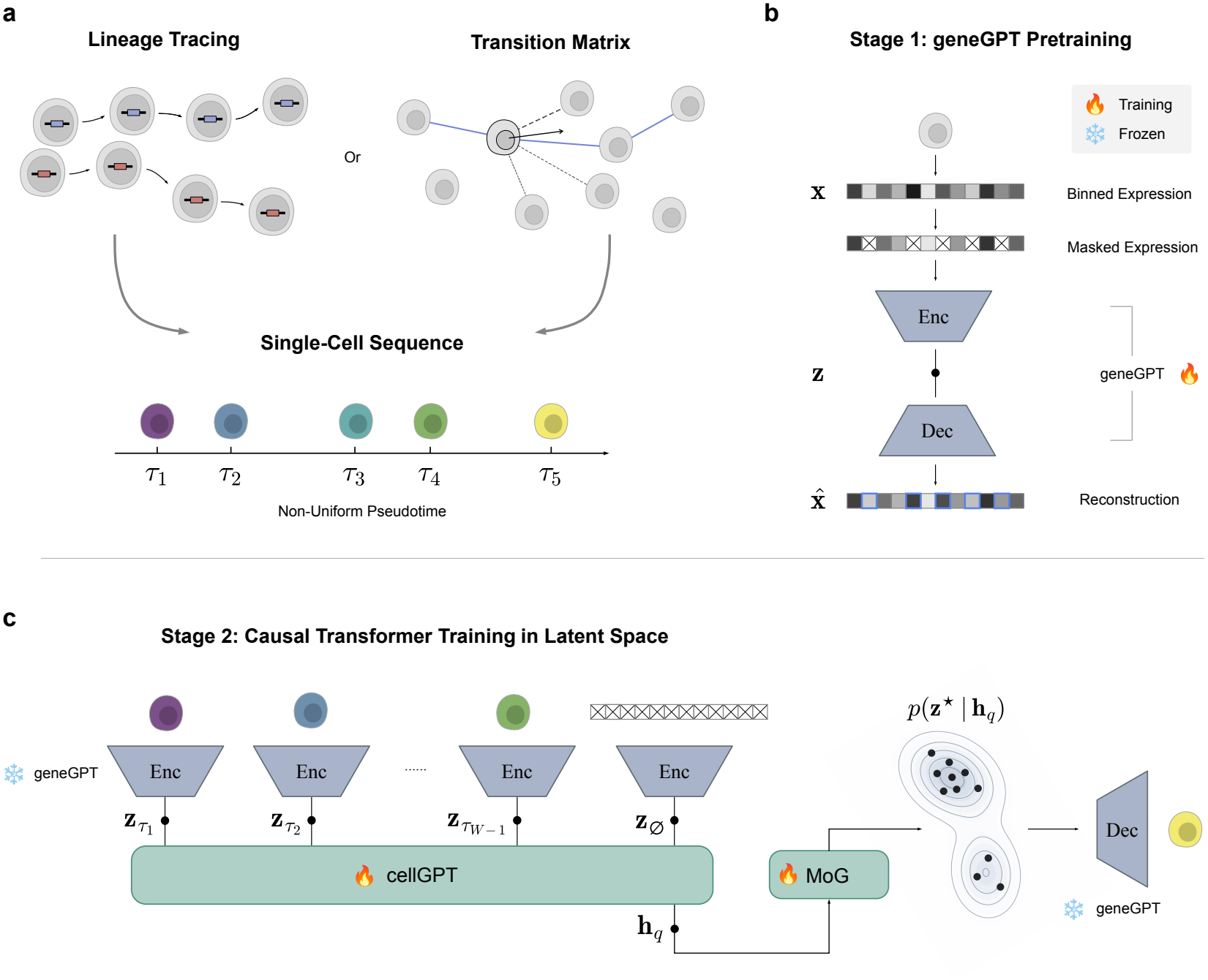
The scTNT model. **a**, Cell-sequence construction. Lineage tracing or a cell–cell transition matrix supplies the temporal relation between cells, and either yields the same format: a pseudotime-ordered sequence of single cells, unevenly spaced along the pseudotime axis *τ*. **b**, Stage 1. geneGPT, a reduced scGPT autoencoder, is pretrained per dataset by masked-value reconstruction: binned expression **x** is partly masked, encoded to **z** by Enc, and decoded back to 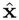 by Dec. **c**, Stage 2. The frozen Enc embeds the *W −* 1 context cells and a fully masked query cell, giving 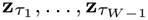 and the query embedding **z**_∅_. The trainable cellGPT, a causal transformer over cell embeddings, reads them into **h**_*q*_, from which a mixture-of-Gaussians head returns a distribution *p*(**z**^*\**^ | **h**_*q*_) over the target cell’s embedding, and the frozen Dec returns the forecast in gene space. Cell colours match **a**, and the forecast corresponds to that sequence’s final cell.

On two lineage-traced systems, haematopoietic monocyte–neutrophil bifurcation and fibroblast reprogramming to induced endoderm progenitors (iEPs), scTNT predicts clonal fate from held-out early single cells more accurately than population methods. In the monocyte–neutrophil bifurcation the single-cell forecast is level with the state-smoothed clonal fate, the outcome of the clones lying nearest to that cell in expression space, and exceeds it in fibroblast reprogramming. Conditioning on a context of earlier clonemates improves the forecast further, by an amount that depends on how much context each system supplies. With this context the forecast exceeds the state-smoothed clonal fate in both systems, and its accuracy matches or exceeds that of Deep Lineage and DestinyNet, which are trained on fate labels from the same lineage-traced clones. Gradient attribution traces the forecasts back to genes at context input, recovering markers the original studies reported for the two routes, each with the correct sign. Overall, we find that modelling the future state of a single cell predicts fate better than modelling how the population around it flows, and that reading its preceding clonemates improves on that.

## 1 Results

### 1.1 The scTNT model

scTNT forecasts the future state of a single cell, and hence its fate, from the cell together with its reconstructed history (Fig. 1). Each cell is represented by its expression profile over a fixed gene panel, together with a pseudotime (Section 3.1). We cast every trajectory into one format, a pseudotime-ordered sequence of single cells (Section 3.2). For lineage-traced data we sample these sequences within each clone, growing a cell’s history backward through transcriptomically nearby predecessors. As cells are ordered by pseudotime, they can be unevenly spaced along the trajectory.

scTNT computes this forecast in a single forward pass, in the latent space of geneGPT, a reduced scGPT autoencoder that we pretrain from scratch per dataset and freeze (Section 3.3). The encoder maps each cell’s binned expression to its cell embedding. A trainable causal transformer, cellGPT, reads the window of past embeddings and contextualizes them. Position enters through rotary embeddings keyed to the pseudotime gap between cells, so the forecaster handles non-uniform spacing without anchoring to an absolute time. A mixture-of-Gaussians head turns the contextualized query into a distribution over the cell’s embedding at the target pseudotime. A frozen decoder returns this prediction to gene space, from which we read expression and fate (Section 3.5).

We evaluate scTNT by fate prediction for held-out clones on lineage-traced systems. Lineage tracing supplies the clonal ground truth, which is the fraction of a clone’s committed cells that reach a given fate. We forecast future cell states from early context, read a fate probability from each forecast, and score these against the clonal ground truth. Two systems are studied here, haematopoietic monocyte–neutrophil commitment (LARRY [1], Section 1.2) and fibroblast-to-iEP reprogramming (CellTag [2], Section 1.3). On the between-branch bifurcations, we compare against population methods, transductive [11, 14] and inductive [16, 17], which model population-level flow between snapshots rather than single-cell histories, and against Deep Lineage [23] and DestinyNet [24], which learn from lineage-traced clones as scTNT does but are trained on fate labels. On every task, the state-smoothed clonal fate is our common reference: each cell is assigned the fate of the clones whose cells lie nearest to it in expression space, with its own clone withheld (Section 3.6).

### 1.2 scTNT recovers clone-heritable fate in haematopoiesis

#### Cell fate prediction within a branch

LARRY reported that monocytes differentiate into a spectrum from neutrophil-like (Neu-like) to dendritic-cell-like (DC-like), and that this spectrum traces back to two distinct clonal origins, a pattern it observed in no other cell type in its data [1]. We first assess whether scTNT can forecast cell states that follow this within-monocyte fate bias, and whether it can predict a clone’s fate more accurately than the early state alone.

For each clone, we forecast its later cell states from contexts of its early cells, and average the Neu-like probability of each forecast into a predicted fraction (Fig. 2a). Across 78 held-out clones, the predicted neutrophil-like fraction tracks the true clonal fraction at Pearson *r* = 0.63 (median across five seeds, range 0.62–0.65, Fig. 2b). This exceeds the state-smoothed clonal fate at *r* = 0.56. All seeds also exceed supervised regressors fitted directly on the clonal Neu-like fractions, using the same genes (ridge *r* = 0.61, random forest *r* = 0.57). scTNT therefore recovers more of a clone’s fate bias from the same early cell states than these baselines, without seeing fate labels during training.

**Fig. 2:**
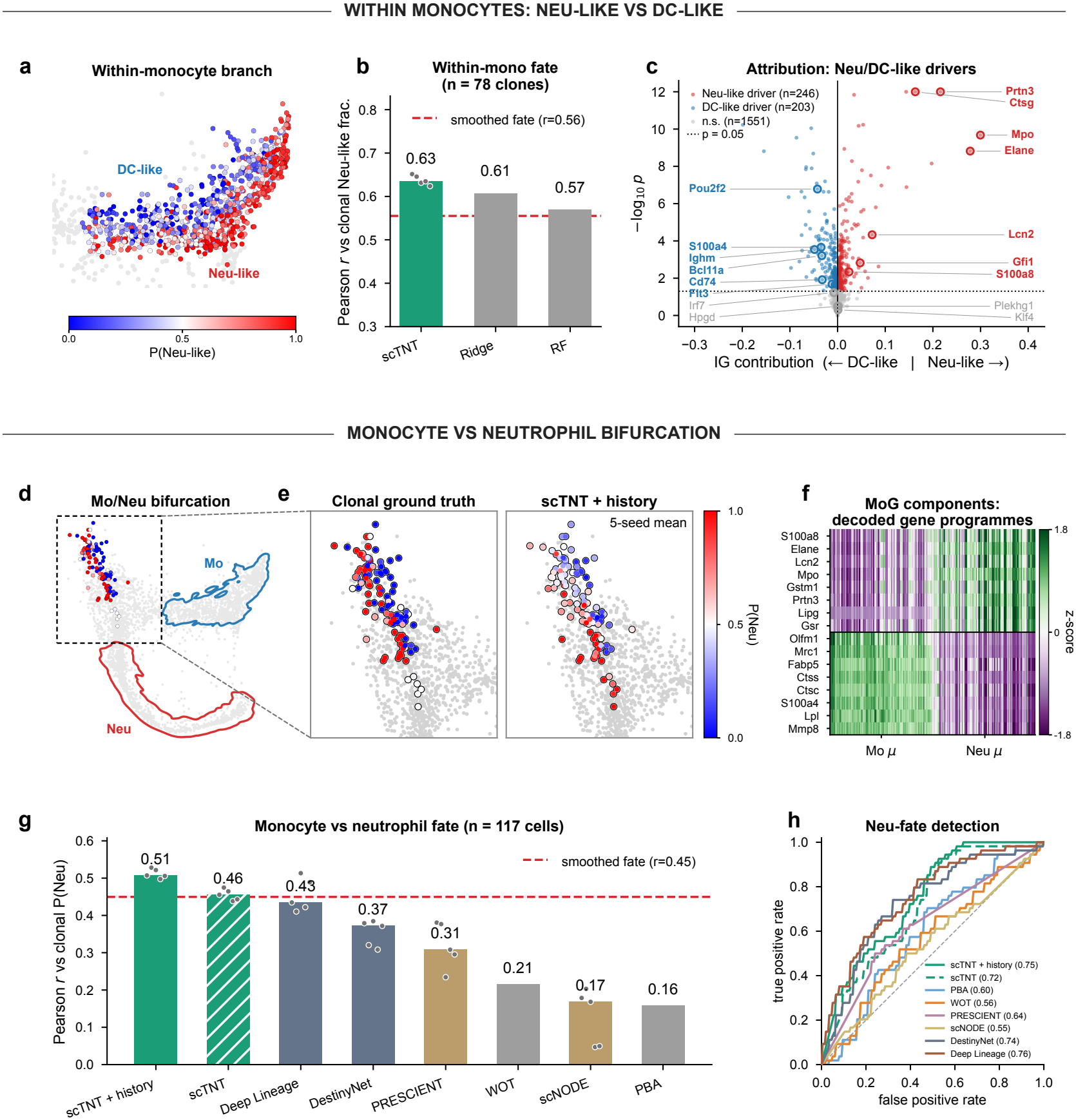
scTNT forecasts clone-heritable haematopoietic fate (LARRY). **a**, Within-monocyte branch on the SPRING embedding [27], each labelled monocyte coloured by its clone’s ground-truth Neu-like fraction. **b**, Clone-level Pearson *r* between predicted and clonal Neu-like fraction (*n* = 78 clones) for scTNT against ridge and random-forest regressors. The scTNT bar is the median across five seeds, with dots per seed. Dashed line, state-smoothed clonal fate (*r* = 0.56). **c**, Integrated-gradients (IG) attribution of the Neu-like versus DC-like forecast direction onto input genes, shown as signed IG contribution against *−* log_10_ *p* from a clone-level one-sample *t*-test. Dotted line, *p* = 0.05. Red, Neu-like drivers (*n* = 246); blue, DC-like drivers (*n* = 203); grey, not significant (*n* = 1551). Labelled genes are fate markers LARRY reported. **d**, Monocyte-versus-neutrophil bifurcation on the SPRING embedding, with the monocyte and neutrophil domains outlined and the evaluation cohort of day-2 progenitors coloured by clonal P(Neu) (*n* = 117). **e**, Clonal ground-truth P(Neu) (left) and the seed-averaged scTNT forecast with history (right) over the evaluation cohort. **f**, Per-cell decoded gene programmes of the two mixture-of-Gaussians components (Mo *µ*, Neu *µ*). Columns are the cells, ordered by their clonal neutrophil fate, and rows are the genes that most separate the components. **g**, Per-cell Pearson *r* between predicted and clonal P(Neu) over the *n* = 117 scored progenitors. Bars are grey for the transductive population methods (PBA, WOT), sand for the inductive ones (scNODE, PRESCIENT), slate for DestinyNet and Deep Lineage, trained on fate labels, and green for scTNT without and with history, the single-cell variant hatched. Bars show the median across five seeds where a method is stochastic, with dots per seed. Dashed line, state-smoothed clonal fate (*r* = 0.45). **h**, ROC curve and area under the curve per method for neutrophil-fate detection (clonal P(Neu) *>* 0.5), with scTNT solid with history and dashed without.

To identify putative cell fate driver genes from each cell and its context, we traced the predicted Neu-like versus DC-like direction back to the input genes with integrated gradients (Fig. 2c, Section 3.5). Among the drivers are the markers LARRY reported for the early progenitors of the two routes [1], *Elane, Mpo* and *Gfi1* on the neutrophil-like side and *Bcl11a, Pou2f2* and *Ighm* on the dendritic and lymphoid side, each recovered with the correct sign. The forecast also draws on further lineage genes, the neutrophil granule proteases *Prtn3* and *Ctsg*, from the same granule programme as *Elane* and *Mpo*. Recovering the early markers of each route, not only mature ones, indicates that scTNT uses these putative drivers to capture fate priming.

#### Cell fate prediction between branches

Monocytes and neutrophils differentiate from a shared progenitor pool on the same landscape (Fig. 2d). LARRY reported fate priming in these progenitors at day 2, with cell-autonomous biases coexisting in the same measured transcriptional state [1]. We ask whether scTNT, trained on within-clone single-cell sequences, reads this split more accurately than the population methods do.

For each of the 117 forecastable day-2 progenitors of held-out clones, we forecast forward and read a neutrophil probability, scored against its clone’s observed outcome (Section 3.6). scTNT’s forecast follows the ground-truth spatial pattern of clonal fate over the progenitors (Fig. 2e). Its mixture-of-Gaussians head represents the bifurcation as two modes, the two components decoding to the same neutrophil and monocyte gene programmes consistently across progenitors, so each forecast is a weighting of two lineage programmes rather than one degenerate mode (Fig. 2f). The neutrophil mode carries a granule set (*Elane, Mpo, Prtn3, Lcn2*) and the marker *S100a8*, and the monocyte mode a monocyte-macrophage set (*Lpl, Ctss, Mrc1*).

Given a single early cell, scTNT predicts clonal fate at Pearson *r* = 0.46, ahead of every population method (Fig. 2g): PRESCIENT reaches *r* = 0.31, and WOT, scNODE and PBA fall between 0.16 and 0.21, as does CellRank (Table S10). This forecast is level with the state-smoothed clonal fate at *r* = 0.45. For detecting the neutrophil-fated cells, it reaches AUROC 0.72 against 0.55 to 0.64 for the population methods (Fig. 2h).

Conditioning the forecast further on a context of the cell’s history raises *r* to 0.51, above the state-smoothed clonal fate in each of the five seeds, and AUROC to 0.75. By comparison, Deep Lineage reaches *r* = 0.43 and AUROC 0.76, and DestinyNet *r* = 0.37 and AUROC 0.74 (Fig. 2g,h). scTNT is more stable across training seeds, with a per-seed standard deviation in *r* of 0.015 from a single cell and 0.013 with history, against PRESCIENT’s 0.061, Deep Lineage’s 0.045 and DestinyNet’s 0.036. The lift from history is diluted, as history is reconstructable for only 28 of the 117 progenitors, the earliest sampled cells having few clonemates preceding them in pseudotime. Restricted to those 28 cells the forecast gains more, from *r* = 0.33 to 0.53 (Supplementary Note S3).

To further validate that this lift comes from the model seeing the cell’s history, we retrained scTNT with the context window reduced to a single context cell (*W* = 2) and compared it with the fate-prediction readout above (*W* = 10) (Fig. S3). Across the five training seeds, the *W* = 2 model reaches a median *r* = 0.43, no higher than the *W* = 10 model read out from a single cell (0.46) and below the same model read out with history (0.51; two-sided Welch’s *t*-test, *p <* 0.001), so the gain follows from the context window of reconstructed cell history.

### 1.3 scTNT recovers clone-heritable fate in reprogramming

Reprogramming of fibroblasts to induced endoderm progenitors follows two trajectories, one leading to successfully reprogrammed cells and the other to a dead-end state that re-expresses fibroblast genes (Fig. 3a) [2]. CellTag reported that clonally related cells tend to follow the same trajectory, suggesting the outcome may already be fixed at the earliest stages of conversion. We assess similarly whether scTNT predicts a clone’s reprogramming outcome from an early cell state more accurately than the population methods.

**Fig. 3:**
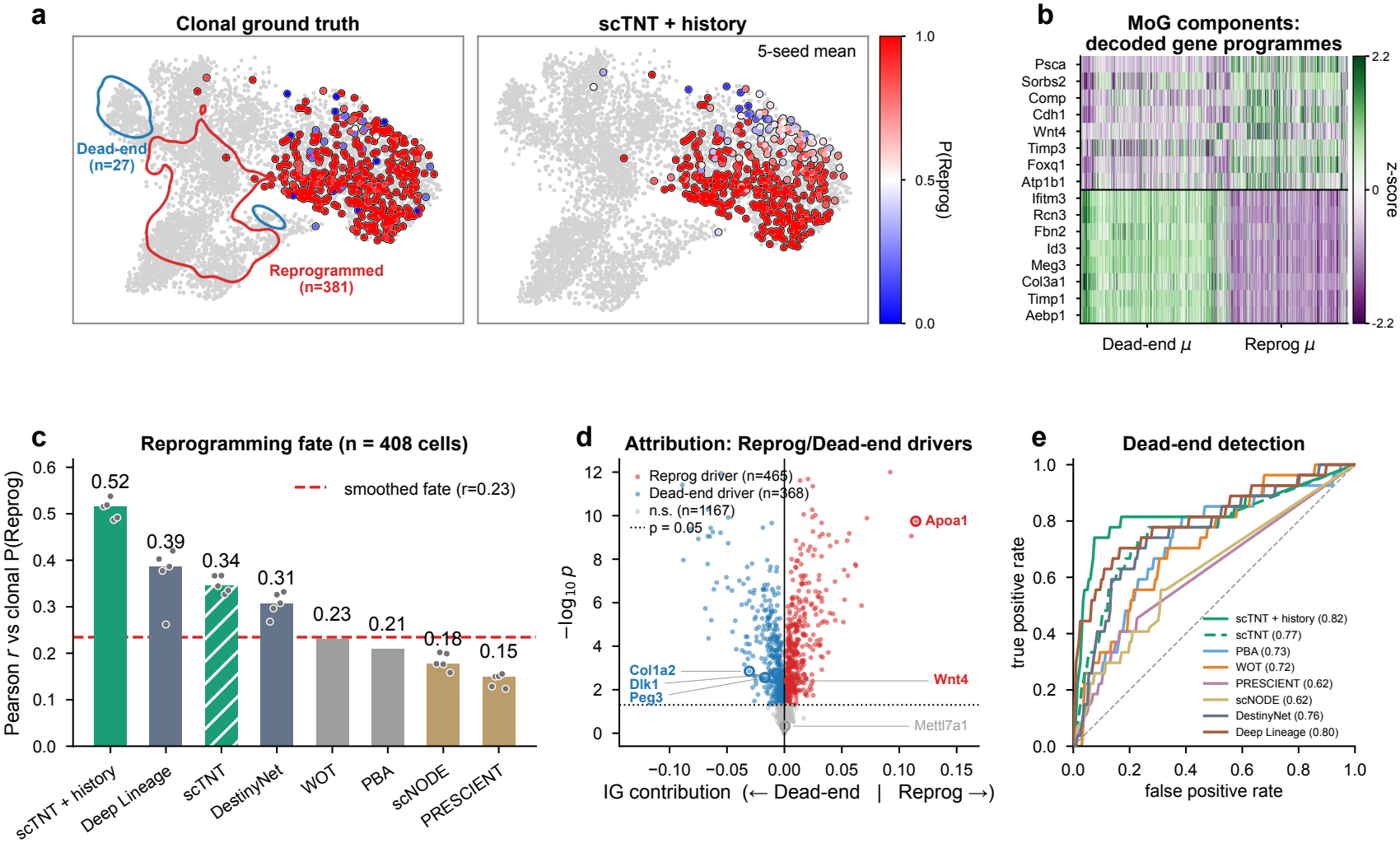
scTNT forecasts fibroblast-to-iEP reprogramming fate (CellTag). **a**, Ground-truth clonal P(Reprog) (left) and the seed-averaged scTNT forecast with history (right) over the 408-cell evaluation cohort on the UMAP embedding [28], coloured from reprogrammed (*n* = 381) to dead-end (*n* = 27), with the two terminal domains outlined. **b**, Per-cell decoded gene programmes of the two mixture-of-Gaussians components (Dead-end *µ*, Reprog *µ*). Columns are the cells, ordered by their clonal reprogrammed fate, and rows are the genes that most separate the components. **c**, Per-cell Pearson *r* between predicted and clonal P(Reprog) (*n* = 408 cells). Bars are grey for the transductive population methods (WOT, PBA), sand for the inductive ones (scNODE, PRESCIENT), slate for DestinyNet and Deep Lineage, trained on fate labels, and green for scTNT without and with history, the single-cell variant hatched. Bars show the median across five seeds where a method is stochastic, with dots per seed. Dashed line, state-smoothed clonal fate (*r* = 0.23). **d**, Integrated-gradients (IG) attribution of the reprogrammed versus dead-end forecast direction onto input genes, shown as signed IG contribution against *−* log_10_ *p* from a clone-level one-sample *t*-test. Dotted line, *p* = 0.05. Red, reprogrammed drivers (*n* = 465); blue, dead-end drivers (*n* = 368); grey, not significant (*n* = 1167). Labelled genes are those CellTag reported for the two routes. **e**, ROC curve and area under the curve per method for dead-end detection (clonal P(Reprog) *<* 0.5), with scTNT solid with history and dashed without.

For each of 408 uncommitted cells from days 6 to 12 of the 28-day reprogramming process, we forecast forward and read a reprogramming probability, scored against its clone’s observed outcome (Section 3.6). Here the two fates are spatially intermixed, the dead-end minority scattered through the reprogrammed majority rather than set apart, and scTNT’s forecast recovers part of that minority (Fig. 3a). The two mixture-of-Gaussians components decode into distinct programmes, without a fate label to organize them (Fig. 3b). The reprogrammed mode carries epithelial genes (*Cdh1, Psca*) and *Wnt4*, while the dead-end mode carries fibroblast and extracellular-matrix genes (*Col3a1, Aebp1, Fbn2*) and an imprinted gene, *Meg3*. CellTag reported *Wnt4* upregulated along the reprogramming trajectory and imprinted genes enriched along the dead-end trajectory [2].

From a single early cell, scTNT predicts the clonal outcome at Pearson *r* = 0.34, clearing the state-smoothed clonal fate at *r* = 0.23 and leading every population method (Fig. 3c). The smoothed clonal fate is far below the *r* = 0.45 of haematopoiesis, reflecting the intermixed landscape (Fig. 3a). Among transductive methods, WOT matches it at *r* = 0.23, with PBA at 0.21 and CellRank at 0.20 (Table S10). The inductive population methods score lower, with scNODE at 0.18 and PRESCIENT at 0.15.

Conditioning scTNT’s forecast on the cell’s history raises its *r* to 0.52. By comparison, Deep Lineage reaches *r* = 0.39 and DestinyNet 0.31 (Fig. 3c). For detecting the minority dead-end cells, scTNT reaches AUROC 0.77 from a single cell and 0.82 with history, against 0.62 to 0.73 for the population methods, 0.80 for Deep Lineage and 0.76 for DestinyNet (Fig. 3e). The gain in *r* from history is larger than in haematopoiesis, with history reconstructable for more cells (345 of 408). Among the cells that carry history, the forecast rises from *r* = 0.33 to 0.52, similar to the lift for such cells in haematopoiesis (Supplementary Note S3).

To test whether the forecast reads a real reprogramming axis, we traced the predicted reprogrammed versus dead-end direction back to the input genes with integrated gradients (Fig. 3d, Section 3.5). It recovers the markers CellTag reported diverging from day 6 [2], *Apoa1* on the reprogrammed side and *Col1a2* with the fibroblast and extracellular-matrix programme on the dead-end side, each with the correct sign. The one regulator CellTag validated by overexpression, *Mettl7a1*, is not significantly attributed: CellTag identified it in later stages of conversion [2], and it is lowly expressed in the early cells the forecast reads.

## 2 Discussion

scTNT is a self-supervised dynamical model that forecasts a cell’s future state from that cell, taking into account its reconstructed past. It marks a departure from population methods, which model how whole populations are transported between snapshots. These models implicitly assume that cells in the same measured state are interchangeable, so that fate depends only on a cell’s current measured expression profile. This assumption is particularly challenged for cell populations defined around cell fate decisions. A cell’s measured expression does not fully determine its fate: lineage tracing reveals clone-heritable fate bias that the transcriptome does not [1]. The observed process is therefore not Markovian in the measured state. To exploit that, scTNT casts every trajectory into a pseudotime-ordered sequence of single cells, and learns to predict a later state in that sequence from the cells before it. Trained without fate labels, it predicts held-out clonal fate on two lineage-traced systems from a single early cell more accurately than the population methods we benchmark. Given the cell’s reconstructed history, the forecast exceeds the state-smoothed clonal fate in both systems, and its accuracy matches or exceeds that of Deep Lineage and DestinyNet, which are trained on fate labels from the same clones.

scRNA-seq destroys the cell it measures, so a cell’s own past is never observed. scTNT conditions instead on a window of earlier clonemates, each standing in for a state its descendant plausibly passed through (Section 3.2). Where a cell has predecessors to stand in for its past, the window improves the forecast by nearly the same amount in both systems (Supplementary Note S3). Across all held-out cells, the improvement is diluted by those that have none. Shrinking the window to a single context cell during training does not raise the single-cell readout, and the full window read out with history stays ahead of it, so the gain follows from the history rather than from the training regime (Fig. S3).

Cells do not differentiate in step, so those collected at the same timepoint can occupy a range of developmental states, an asynchrony whose width varies between clones. We therefore place cells on a pseudotime axis and have scTNT encode the pseudotime gap between cells rather than their ordinal position in the context window (Section 3.3). Experimental time is also protocol- and system-specific, so a day in one study is not a day in another, whereas a progression coordinate is in principle comparable across studies. We do not test this here, since scTNT is trained separately on each dataset, but we regard the axis as a natural option for a model spanning many differentiating systems.

scTNT has two limitations: in silico perturbations reach its forecast only through the frozen geneGPT embedding, and its fate probabilities can be affected by the branch mix of its training clones. First, the embedding is not guaranteed to register a single-gene change, whereas a linear representation such as PRESCIENT’s does so by construction [16]. Adapting scTNT to perturbation prediction would mean fine-tuning geneGPT or giving it an explicit perturbation-conditioning mechanism. Second, training draws one target per clone with clones weighted equally, so a skew of the eligible clones towards one branch can shift the predicted fate probabilities. Balancing the branch mix would require the fate labels the model is trained without, so we did not adopt it.

A concrete next step would be to pool the haematopoietic datasets curated in scLTdb [29] and test whether scTNT generalizes when whole datasets, rather than clones, are held out. Because scTNT’s forecasts are cell states rather than fate labels, held-out datasets could also show whether they anticipate fates absent from training, such as rare or unannotated ones. Even so, the lineage-traced cells such resources aggregate remain far fewer than those used to pretrain static single-cell encoders [26]. The lineage relation need not come from an engineered barcode: it can also be read from natural ones such as antigen-receptor clonotypes or somatic and mitochondrial variants, reaching human tissue. Sequences can also be sampled from a velocity-derived Markov chain in place of a clone (Section 3.2), a construction we do not evaluate here. Such sequences are less grounded but can be built from almost any scRNA-seq dataset, which points to how a model of single-cell dynamics might be scaled. scTNT takes the same sequence format from either source, so if the axis transfers one could pretrain on the abundant weak supervision and anchor on the scarce strong kind.

## 3 Methods

scTNT forecasts the future state of a single cell from itself and its own history. Given a cell and its history, the task is to predict its expression profile at a target pseudotime later along the trajectory, and hence its fate. We represent every trajectory in one unified format: a pseudotime-ordered sequence of single cells, obtained either by sampling within a lineage-traced clone or by sampling a Markov chain from a cell-cell transition matrix such as RNA velocity (Section 3.2).

scTNT operates in the latent space of a frozen single-cell autoencoder geneGPT = Dec *◦*Enc, built on the scGPT architecture, and requires only a single forward pass (Fig. 1). The frozen encoder Enc maps each observed cell to a latent cell embedding **z**. A trainable autoregressive dynamics model cellGPT reads the sequence of cell embeddings and predicts a distribution over the future cell embedding at the target pseudotime. The frozen decoder Dec returns this prediction to expression space (Section 3.3).

### 3.1 Preprocessing

Each dataset is restricted to a fixed gene panel, and every cell is represented by a binned expression profile **x** and a pseudotime. The gene panel is initialized with manually curated genes and the top highly variable genes. We then bring its transcription-factor content up to a fixed quota using CollecTRI [30], so that lineage-defining regulators are represented even when they are not highly variable. The resulting panel of *G* = 2000 genes comprises 200 transcription factors and 1800 non-transcription-factor genes. Following scGPT [26], each cell’s expression is binned into discrete quantiles to give **x**. Pseudotime is computed by graph diffusion from root cells over the cell neighbour graph. We retain clones that occupy enough pseudotime bins to yield an ordered sequence, and split these retained clones, rather than cells, into training, validation, and test sets, which induces the cell-level split. Further preprocessing settings are given in Supplementary Note S1.

### 3.2 Cell-sequence construction

We order cells by pseudotime rather than by the time at which they were collected. Clones progress at different rates, so a cell’s collection time confounds how far it has differentiated with how fast its clone happened to move, and cells sampled on the same day sit at different points along their trajectories. Pseudotime measures progression itself, which makes sequences from different clones comparable. Each cell therefore carries its binned expression profile **x** and a scalar pseudotime. We discretize this pseudotime into *T* bins and give each cell the pseudotime bin *τ* ∈ {0, …, *T −*1} it falls in. A cell sequence orders single cells by *τ*, and cellGPT reads *W −* 1 consecutive cells as context to forecast a target cell *c*^*⋆*^ at a later target pseudotime *τ* ^*⋆*^, forming a window of size *W* (Section 3.3). Within the window, a cell’s position is its pseudotime rather than its ordinal slot. A sequence is assembled from observed cells, which do not fall at even pseudotime intervals, so consecutive cells in a window are unevenly spaced. cellGPT is built for this non-uniform spacing, using rotary embeddings that encode relative pseudotime rather than absolute position (Section 3.3). The model is not tied to the discretization: pseudotime enters cellGPT only through this embedding, which treats positions as real numbers, so continuous pseudotime is admissible and the binning is a sequence-construction choice (Supplementary Note S9).

#### Construct from lineage-traced datasets

A lineage-traced clone is a set of cells that share a barcode but spread across pseudotime, sometimes with several cells in one pseudotime bin, so a clone forms a bushy graph rather than a single path. We therefore sample cell sequences from each clone (Algorithm 1). A target cell *c*^*⋆*^ is drawn from a pseudotime bin *τ* ^*⋆*^ that has at least one clone cell in an earlier bin, and its history is grown backward: at each step a predecessor is sampled from the clone’s cells in earlier bins under a radial basis function (RBF) kernel on their distance in geneGPT’s frozen latent space to the current cell *c*,

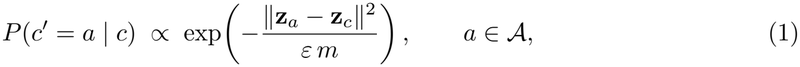

where *A* is the set of earlier-bin cells, *ε* is a temperature, and *m* is the median squared distance over *A*, so the bandwidth adapts to the clone’s local scale. The RBF kernel favours transcriptomically nearby predecessors and traces a coherent path through the clone, particularly in the case of branching. Backward chaining continues until no earlier-bin cell remains. Because both the target cell and the backward chain are sampled, repeated draws from a clone give diverse sequences that act as data augmentation, while the strictly decreasing bins keep every sequence ordered in pseudotime. Each training epoch draws one sequence from every training clone, so clones contribute equally to training.

#### Construct from RNA velocity

For data without lineage barcodes, cells cannot be grouped into clones. However, if local cell-cell transitions can be inferred from data, these can be used as a surrogate for ground-truth dynamics to derive single-cell sequences. For example, based on RNA velocity, scVelo yields a row-stochastic transition matrix **P** [19], with **P**_*ij*_ the probability that cell *i* transitions to cell *j* among its transcriptomic neighbours. Cytopath [31] draws Markov-chain random walks from this transition matrix starting at velocity root cells and keeps those that end in a terminal state, each giving an ordered trajectory of cells. A walk may visit several cells in the same pseudotime bin, so one cell per bin is sampled, resulting in an ordered sequence like a clone sequence. A Markov chain thus plays the role a clone plays under lineage tracing, and sampling many walks augments the training set. Both datasets benchmarked in this paper are lineage-traced, so no reported result uses this construction.

##### Algorithm 1

Lineage-traced cell-sequence construction

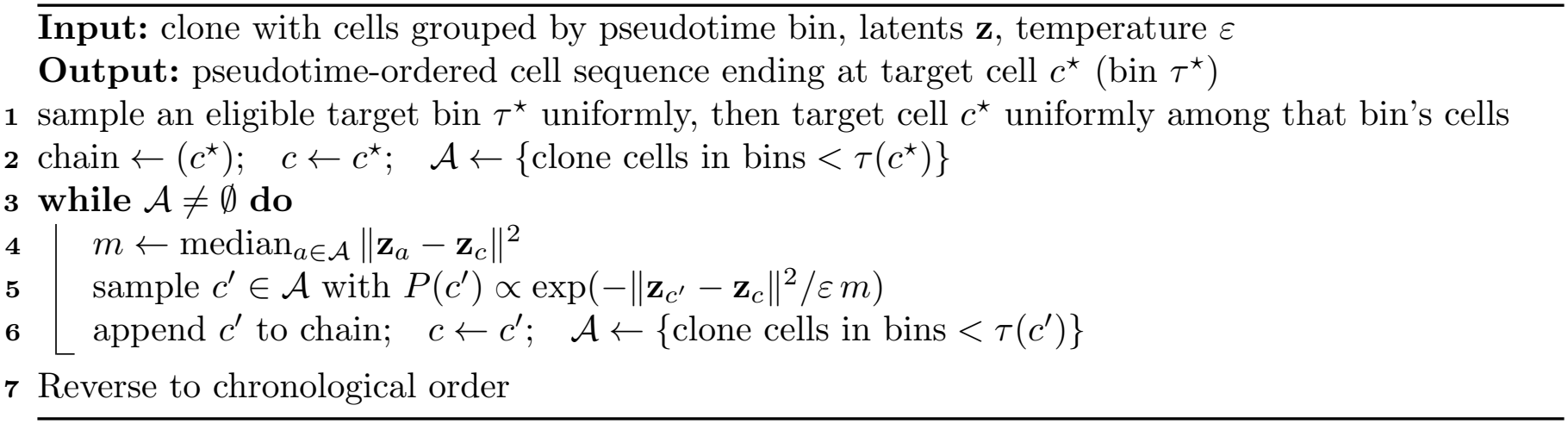

### 3.3 Model architecture

#### Autoencoder

geneGPT is a reduced scGPT architecture [26] that we pretrain from scratch on each dataset and then freeze, with two transformer layers, two attention heads and a latent width of *D* = 64. It is a transformer encoder over a cell’s transcriptomic profile: each gene enters as the sum of its gene token embedding and an embedding of its binned expression value, alongside a prepended ⟨cls⟩-token. We extract the ⟨cls⟩-token hidden representation from the final layer as cell embedding **z** ∈ ℝ^*D*^ and denote this process as the encoder Enc : **x** ↦ **z**. We then use the scGPT MVC decoder, denoted as Dec : **z** ↦ **x**, to reconstruct per-gene expression from the cell embedding directly by inner product with geneGPT’s gene token embeddings. The forecaster consumes only per-cell embeddings, so the encoder is a modular component, and the same interface accepts a full pretrained encoder.

#### Dynamics model

cellGPT is a causal transformer [32] with customized rotary position embedding that receives a sequence of cell embeddings **z** at non-uniform pseudotime bins. It reads the window of per-cell latents and returns a contextualized latent **h** for each cell, which can then be processed by a prediction head, giving a distribution of the target cell embedding. The transformer is causal: an attention mask lets each cell latent attend only to itself and to earlier cells in the window. When the number of cell embeddings is smaller than cellGPT’s context window size *W*, we pad to the full window and mask the pad positions in the attention.

#### Customized rotary position embedding

Pseudotime enters cellGPT through rotary position embeddings (RoPE) [33], which rotate every query and key by an angle set by its position, so that an attention score depends only on the difference of the two positions. Unlike conventional RoPE, we key the rotation to a cell’s pseudotime *τ* rather than its ordinal slot,

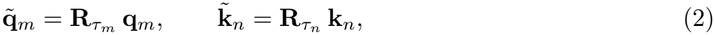

where **R**_*τ*_ is block-diagonal with 2 *×* 2 rotations of the *i*-th coordinate pair by angle 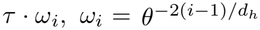 (*d*_*h*_ the per-head dimension, *θ* a fixed base). The attention logit then depends on the two cells only through their pseudotime gap *τ*_*m*_ *− τ*_*n*_, not their ordinal distance (Supplementary Note S9):

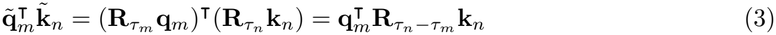

This way, the model is aware of non-uniform pseudotime gaps while remaining agnostic to absolute positions, preventing it from anchoring predictions to an absolute pseudotime bin.

#### Forecasting in latent space

To forecast the target cell *c*^*⋆*^ at target pseudotime *τ*^*⋆*^, we place the query cell embedding **z**_∅_, initialized from geneGPT’s encoding of a fully masked cell, at the last position in the length-*W* window.

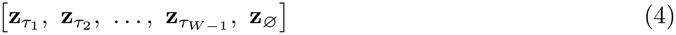

The preceding *W −*1 context latents are cell embeddings of available history taken from the constructed cell sequence (Section 3.2), padded to fixed length when the history is short. Running cellGPT causally, the query attends over the whole context, and its output hidden state **h**_*q*_ summarizes the forecast. A mixture-of-Gaussians (MoG) head [34] then maps **h**_*q*_ to a distribution over the target latent **z**^*⋆*^:

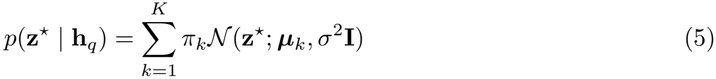

where *K* is the number of components, ***µ***_*k*_ ∈ ℝ^*D*^ component means, *π*_*k*_ mixing weights from a softmax over components, and *σ*^2^ an isotropic variance. The variance follows a schedule that tightens with pseudotime, 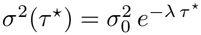, with 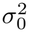 learned and *λ* fixed. We set *K* = 2 on both datasets: the number of committed fates each system bifurcates into, and the fewest components that can represent a bifurcation rather than a single state.

### 3.4 Training

#### geneGPT pretraining

In stage one, we pretrain geneGPT from scratch on each dataset with scGPT’s masked-value self-supervised objective [26]: a random fraction of each cell’s binned expression values is masked, and the model reconstructs the masked values from the unmasked genes, both from the per-gene hidden states and from the ⟨cls⟩-token cell embedding through Dec. This jointly trains the encoder Enc and the decoder Dec. These two reconstruction terms are the only objectives that carry weight. In the later stage, we train cellGPT and its MoG head to model the density of the target latent while keeping geneGPT frozen.

#### Objective

The primary loss term for cellGPT is the negative log-likelihood of the target latent **z**^*⋆*^ = Enc(**x**^*⋆*^) under the predicted MoG mixture (Eq. 5),

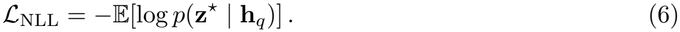

We add a gene-space loss term where each component mean is decoded through the frozen Dec then weighted and compared to the target expression,

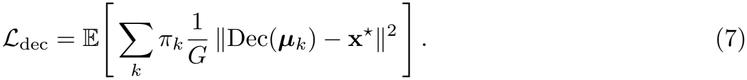

The gene-space sum excludes the prepended ⟨cls⟩ position, so *ℒ*_dec_ is averaged over the *G* genes alone. That position carries no gene measurement, only the cell embedding **z**, which *ℒ*_NLL_ scores in latent space instead. The total loss is *ℒ* = *ℒ*_NLL_ + *β ℒ*_dec_ with a small weight *β* = 0.1 (Table S4). The checkpoint we evaluate is the one with the lowest exponentially smoothed validation *ℒ*.

#### Forecast-horizon augmentation

When a cell sequence is loaded for training, we reserve a random gap between the context window and the target cell, so the forecast horizon varies across training examples. From the target’s ordered predecessor bins, we draw a gap *g* uniformly between one and the number of those bins, then drop the *g −* 1 bins closest to *τ* ^*⋆*^, so the remaining context ends *g* places earlier in that list. scTNT is therefore encouraged to learn both short- and long-range predictions.

#### Identity initialization

We zero-initialize the output projection of every attention and feed-forward block in cellGPT and omit the final layer normalization, so at initialization every residual update vanishes and cellGPT is an identity transformation, i.e. each contextualized latent **h** equals its input **z**. Stage two training then learns history-dependent updates on top of this identity, keeping cellGPT’s outputs within geneGPT’s latent space from the start.

### 3.5 Inference and attribution

#### Expression forecasting

At inference we turn the mixture of Eq. 5 into a forecast in expression space. The point forecast is the mixture mean 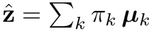, and decoding returns it to expression, 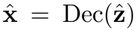. Every forecast we score is this mean. The mixture can also be sampled, and its components decoded individually.

#### Fate prediction

We predict fate by classifying a forecasted cell’s decoded expression against labelled reference cells that are reconstructed through the same frozen autoencoder, so query and reference expression lie in the same space. A *k*-nearest-neighbour (*k*NN) classifier gives each forecasted cell a soft label: the distance-weighted fraction of fates carried by its *k* reference neighbours. An early cell’s predicted fate probability 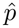 is then the mean of these soft labels over its forecasts. We predict fate from a single cell, and from that cell together with its reconstructed history. Predictions are scored against the observed fate fraction *p* of the clone the early cell comes from, following [1].

#### Integrated-gradients attribution

We attribute the forecast’s fate score to the genes of the context cells. This requires a score differentiable in the input, and the *k*NN classifier is not. Therefore, as a differentiable surrogate, we fit a logistic regression on the geneGPT latents of those labelled reference cells. Its logit 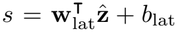 scores a forecast along the fate axis. Integrated gradients [35] accumulate *∂s/∂***X** along the straight path from a zero-expression baseline to the observed expression in context, scaled by the input. Since *s* depends on the context only through the forecast, this gradient runs through the frozen encoder, cellGPT, and the MoG head, giving a signed attribution score for every context gene at each history position. We average these scores over the history window into a per-gene attribution *ā*, positive when a gene pushes the forecast towards one fate and negative towards the other. The path integral uses a right Riemann approximation with 128 steps. Attributions come from the model with seed 42. Within each clone, we average *ā* uniformly over its context draws and weight each forecast bin by the share of the clone’s committed cells that fall in it, then average uniformly across clones. Each gene is then ranked by its signed effect and tested against zero with a two-sided one-sample *t*-test over clones (*n* = 78 for LARRY, *n* = 39 for CellTag, the cohort clones with committed cells in a later bin to forecast into), without adjustment for multiple comparisons. Under Benjamini–Hochberg adjustment at a false discovery rate of 5%, 310 of the 449 genes with *p <* 0.05 remain significant on LARRY and 735 of the 833 on CellTag, including every driver named in the Results. The adjustment is applied to the genes with a non-zero attribution in at least one clone (1299 on LARRY, 1552 on CellTag). Integrated gradients are correlational: they report which expressed genes the prediction relies on, not a causal effect on fate. Genes labelled in the attribution panels are canonical fate markers, taken from the differentially expressed genes each original study reports between the two routes (LARRY’s Fig. 4D, 4E and 4G [1]; CellTag’s Fig. 4b [2]).

### 3.6 Fate-prediction benchmarks

Across tasks we score by the Pearson correlation between predicted and ground-truth fate. Each score is the median over five seeds for scTNT and the neural-network baselines, reported with the per-seed range. The remaining baselines are deterministic or run once at a fixed seed. The readout is the same in every task (Section 3.5), with the labelled reference cells disjoint from the evaluation set. All tasks also share one baseline as reference, the state-smoothed clonal fate, which reads fate from observed clonal outcomes rather than by forecasting. For this, each cell is assigned the distance-weighted mean of its neighbours’ clonal fate probability, taken over cells from all splits with the cell’s own clone removed, with *k* = 25 (Supplementary Note S4) in a 50-dimensional principal-component space. This follows the smoothing upper bound idea of LARRY [1], which instead fixes a random half of the clones as the label source, scores cells from the other half, and takes a plain average over 400 neighbours (its supplementary section 13.5). Ours is computed on the cells every method is scored on, and unlike LARRY’s half-sample estimate it carries no upper-bound argument, so a forecaster may exceed it. Task-specific elements including the ground truth, the clone or cell filter, and the baselines are defined below.

#### Within-monocyte fate

This task tests scTNT on the two monocyte differentiation routes LARRY reported, predicting each clone’s fate bias from its early cells (Section 1.2). Cells carry a two-way label, neutrophil-like monocyte (Neu-like) or dendritic-cell-like monocyte (DC-like), and a clone’s ground-truth bias is defined by its Neu-like fraction *p* = *n*_Neu-like_*/*(*n*_Neu-like_ + *n*_DC-like_) over its labelled monocytes. In this task, we define cells with pseudotime bin *τ ≤* 8 to be early cells and *τ >* 8 to be later. We thus keep clones that have cells in both the early and later pseudotime and at least three labelled monocytes, giving *n* = 78 evaluation clones. For each clone, we sample 5 independent context draws from its early cells and forecast from each, then average the Neu-like probabilities uniformly over all forecasts in later pseudotime bins (*τ >* 8) into a predicted fraction. The reference cells are labelled monocytes from the training split.

We compare against the state-smoothed clonal fate and two supervised baselines fitted directly on the ground-truth Neu-like fractions. The smoothed clonal fate here reads the clonal Neu-like probability, scored per clone. The supervised baselines are a cross-validated ridge (penalty from 10^*−*2^ to 10^6^) and a random forest (200 trees), each fitted on the training clones with the mean binned expression over all of a clone’s early cells as features and its Neu-like fraction as target, then evaluated on the test clones.

#### Monocyte–neutrophil bifurcation

This task predicts the monocyte-versus-neutrophil fate of each early progenitor cell, with the clonal neutrophil probability as the ground truth (Section 1.2). Specifically, *p* = *n*_Neu_*/*(*n*_Neu_ + *n*_Mo_), the fraction of the clone’s committed day-4 and day-6 cells that are neutrophils rather than monocytes.

We compare against four population methods, which model population-level flow rather than a cell’s own history, and against DestinyNet and Deep Lineage, which learn from lineage-traced clones but are trained on fate labels. Two of the population methods are transductive, computing fate on a pooled dataset that already includes the evaluation cells and their later states: optimal transport between timepoints (WOT, [14]) and a steady-state committor over a graph of all cells (PBA, [11]). Two are inductive, fitting on the training population and generalizing to evaluation cells: a generative population-dynamics model (PRESCIENT, [16]) and a neural ordinary differential equation (scNODE, [17]). DestinyNet and Deep Lineage are inductive as well. DestinyNet is trained on pairs of a training clone’s early cell and a later clonemate, labelled by the later cell’s type, and scores a held-out cell by the relations it predicts to a labelled reference set [24]. Deep Lineage is trained on series of one cell per collection day within a training clone, labelled by the state of the last cell [23]. In the Supplementary Information we also report CellRank, another transductive method, on this task and on reprogramming (Supplementary Note S8). A comparison of scTNT with these methods and other related works is given in Supplementary Note S6.

The evaluation cohort is defined by experimental day: the 118 day-2 progenitors of held-out clones. One of them occupies the cohort’s highest pseudotime bin and so has no later bin to forecast into; every method, and the smoothed clonal fate, is therefore scored on the remaining 117. The population baselines run natively on the experimental-day axis, and we report them on that axis in the main results and on scTNT’s pseudotime axis in the Supplementary Information (Table S9). PRESCIENT is the only baseline with more than one published variant, two growth-weighting schemes; we report the stronger, which is the uniform variant on both datasets (Supplementary Note S7). scTNT forecasts forward from each progenitor cell, reading a neutrophil probability from every decoded state, averaged uniformly over the forecast bins later than the cell’s own (Section 3.5). We read scTNT two ways: from that single progenitor cell, and from the cell together with its reconstructed history. An ablation that shrinks the context window itself during training, separating the contribution of cell history, is given in Fig. S3.

Each baseline is read out as a two-class neutrophil probability, matching the ground truth. WOT’s optimal transport carries a set of day-6 cells that are neither labelled monocytes nor neutrophils. Therefore, we renormalize the fate probability to condition on these two labelled types so that it estimates the same quantity as the clonal ground truth. For PBA we use labelled monocytes and neutrophils as the two absorbing sinks of its cell-graph Markov chain, and read each progenitor’s neutrophil probability as its probability of absorption into the neutrophil sink. For scTNT and the two inductive population baselines we read fate with the same *k*NN procedure (*k* = 25, PCA-50), fitted on the same set of labelled monocytes and neutrophils in the training set, but within each method’s own reconstruction space (Supplementary Note S7). The *k*NN classifiers are soft except for PRESCIENT, whose native readout is a hard fraction over its many-sample ensemble. DestinyNet’s neutrophil probability is the share of neutrophil votes among its neutrophil and monocyte votes on the same reference set as in the *k*NN procedure, and Deep Lineage’s is its classifier’s output for the day-2 cell. The smoothed clonal fate here reads the clonal neutrophil probability from the day-2 cells, scored per cell. Full per-baseline configurations are given in Table S6. We report the per-cell Pearson correlation against *p* over the 117 cells, and the area under the ROC curve for detecting the neutrophil-fated cells (those with *p >* 0.5).

#### Fibroblast-to-iEP reprogramming

This task predicts each early cell’s fate against the clonal reprogramming probability (Section 1.3). Specifically, *p* = *n*_Reprog_*/*(*n*_Reprog_+*n*_dead-end_), the fraction of the clone’s committed cells that are successfully reprogrammed rather than reaching the dead-end. The evaluation cohort is the 408 uncommitted cells, neither reprogrammed nor dead-end, at day 12 or earlier of the 28-day time course, spanning 50 clones. Here clones are groups of cells that share a CellTag signature [2], and the curated release we use, scLTdb, carries clonal labels from day 6 onward [29].

We compare against the same four population baselines, DestinyNet, Deep Lineage and the state-smoothed clonal fate as in LARRY’s monocyte–neutrophil bifurcation, again on the experimental-day axis in the main results and, for the population baselines, on the pseudotime axis in the Supplementary Information (Table S9). All keep the settings used in that task, with only data-specific changes (Supplementary Note S7). Because this cohort spans several days rather than one, each inductive population method integrates every evaluation cell forward from its own day to the terminal timepoint.

Fate is read the same way over the committed reprogrammed and dead-end cells: WOT’s transport mass renormalized onto the two, PBA’s absorption read into the reprogrammed sink, the shared *k*NN reference restricted to them for scTNT and the two inductive population baselines, and DestinyNet’s votes counted over them. Deep Lineage’s classifier reads each cohort cell alone on its collection day; its training series are built within the clones defined in scLTdb and the readout with earlier clonemates is given in Table S8. scTNT is again read out both ways. The smoothed clonal fate here reads *p* from the early uncommitted cells, scored per cell. We report the per-cell Pearson correlation against *p* over the 408 cells, and the area under the ROC curve for detecting the minority dead-end cells (*p <* 0.5, 27 of the 408).

## Data availability

All datasets are publicly available. The LARRY in vitro haematopoiesis dataset was downloaded from the processed files that its authors list at https://github.com/AllonKleinLab/paper-data. The CellTag reprogramming dataset was taken from the curated scLTdb release at https://doi.org/10.5281/zenodo.12176634, and its cell barcodes from the authors’ count matrix under GEO accession GSE99915. For the RNA velocity analysis, the spliced and unspliced counts of CellTag were taken from the processed file released by the CellRank authors at https://doi.org/10.6084/m9.figshare.13105481. The CollecTRI network is available at https://doi.org/10.5281/zenodo.8192729, the HCOP orthology table at https://www.genenames.org/tools/hcop/, and the KEGG gene sets in the Enrichr library KEGG_2019_Mouse at https://maayanlab.cloud/Enrichr/.

## Code availability

Code for scTNT can be found at https://github.com/wenjie-fan/scTNT.

## Acknowledgements

Funded by the Federal Ministry of Research, Technology and Space (BMFTR) and the Baden-Württemberg Ministry of Science as part of the Excellence Strategy of the German Federal and State Governments. W.F. and A.O. are supported by the AI2050 program at Schmidt Sciences and the Hector Foundation. The authors thank the International Max Planck Research School for Intelligent Systems (IMPRS-IS) for supporting W.F.

## Author contributions

W.F., A.O. and M.C. conceived the study. W.F. developed and implemented the method and performed the experiments and analyses. W.F. wrote the manuscript. A.O. and M.C. supervised the work.

## Supplementary Information

### S1 Dataset preprocessing

Both datasets are lineage-traced and pass through one pipeline: restrict genes to the scGPT vocabulary, build a cell neighbour graph, derive a graph-diffusion pseudotime from root cells, keep the clones that span enough pseudotime to form a sequence, split those clones into training, validation and test sets, then select the gene panel and bin expression (Section 3.1). Table S1 gives every setting for both. Two steps are restricted to the training clones, the gene panel selection and the geneGPT pretraining, which then carry over to validation and test. The neighbour graph is computed once over all cells, and each pseudotime once over its own cell set.

**Table S1:**
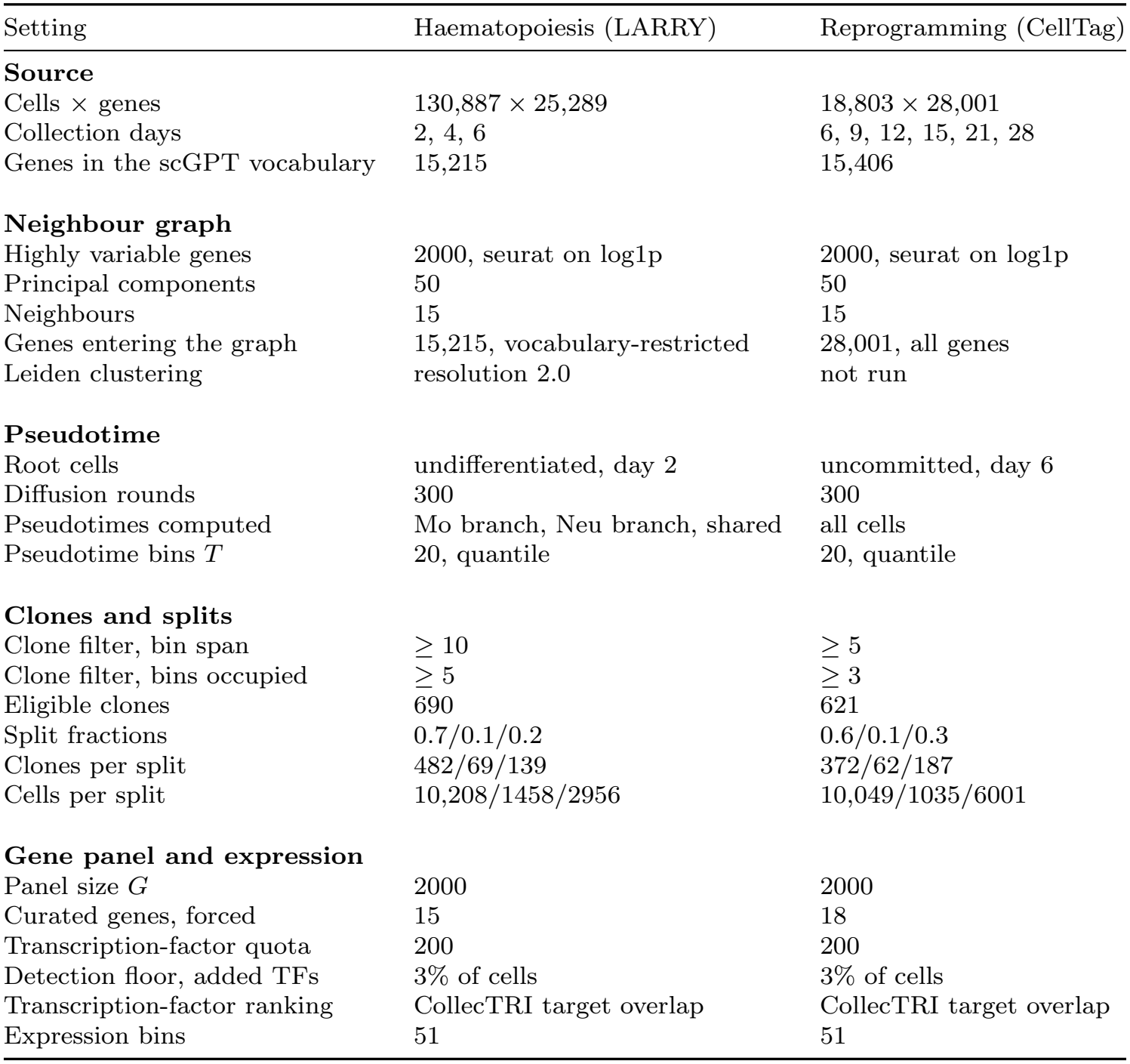
Preprocessing settings. Split fractions are training/validation/test and are applied to clones, which induces the cell split shown. The clone split and the tie-breaking in expression binning use seed 42 on both datasets.

#### Sources

LARRY is the in vitro haematopoiesis dataset [1], composed of 130,887 cells from a lineage-barcoded differentiation of haematopoietic progenitors, collected on days 2, 4 and 6, over 25,289 genes. Its published expression matrix is library-size normalized to a common per-cell total of 2878.75 on a linear scale, and the neighbour graph is built on its log(1 + *x*) transform. From the same release we take the clone matrix, the metadata (collection day, cell-type annotation and SPRING coordinates [27]) and its trajectory annotations (the monocyte–neutrophil trajectory and the neutrophil trajectory).

CellTag is the mouse embryonic fibroblast to induced endoderm progenitor (iEP) reprogramming dataset [2], taken from the curated scLTdb release [29]: 18,803 cells over 28,001 genes, collected on days 6, 9, 12, 15, 21 and 28, with a clone assignment for every cell. The release carries expression normalized to a 10^4^ per-cell total, also on a linear scale. It also carries the fate annotation we use throughout: 2817 reprogrammed cells, 601 dead-end cells and 15,385 still uncommitted.

#### Gene vocabulary

A gene is kept when its uppercase symbol appears in scGPT’s vocabulary, a list of human symbols. This keeps 15,215 of 25,289 genes for LARRY and 15,406 of 28,001 for CellTag. Matching is on the symbol alone, with no orthologue remapping. Because geneGPT is pretrained from scratch on each dataset (Section 3.4), the scGPT vocabulary supplies a token index with no pretrained human embedding, so a mismatched symbol only changes which integer a gene is given. Against HCOP [36], a database of cross-species orthology predictions, the uppercase symbol is an asserted human orthologue for 98.4% of the genes kept on LARRY and 99.1% of those kept on CellTag. One curated gene is affected: *Mettl7a1*, a reprogramming driver validated by the CellTag authors [2], has no vocabulary entry, so in the reprogramming task we carry it under the symbol *Mettl7a*, which the uppercase match then resolves to the human orthologue *METTL7A*.

#### Neighbour graph

On log(1 + *x*) expression we take the top 2000 highly variable genes, 50 principal components over them and a 15-nearest-neighbour graph, using scanpy [37]. UMAP embeddings [28] are computed for visualization only. For LARRY we additionally cluster with Leiden at resolution 2.0 [38] and assign the clusters to a monocyte and a neutrophil branch within the release’s monocyte–neutrophil trajectory (Fig. S1). CellTag needs no clustering. The two graphs for LARRY and CellTag differ in which genes they see: on LARRY the scGPT vocabulary restriction is applied when the data are loaded and the graph is built on what survives, while on CellTag the graph is computed first and sees all 28,001 genes.

#### Pseudotime

Pseudotimes are computed by graph diffusion from root cells, following the procedure of LARRY [1]. We use the neighbour graph, drop self-loops and row-normalize it, giving an operator **P** whose rows sum to one, then propagate a binary root indicator for the 300 rounds LARRY uses, *y ←* (1 *− γ*) **P***y* + *γ y* with a self-weight *γ* = 0, so each round replaces a cell’s value with the mean over its neighbours. The root cells are the undifferentiated cells collected on day 2 for LARRY, and the uncommitted cells collected on day 6 for CellTag. A rank transform then maps the diffused values uniformly onto [0, 1], and we invert them so that pseudotime increases away from the root. We further discretize it into *T* = 20 quantile bins. The eligibility filter below counts distinct occupied bins, sequence construction takes at most one cell per bin, and at inference the forecast targets are the bins later than a cell’s own.

#### LARRY branches

LARRY carries two tasks, and they were built in sequence: the within-monocyte task under the monocyte branch’s own pseudotime, then the monocyte–neutrophil task under one pseudotime shared by both branches. We first derive the neutrophil and monocyte branches by assigning Leiden clusters to them, guided by the cell-type annotation and the canonical monocyte and neutrophil markers *Csf1r* and *S100a8* (Fig. S1a–c). *Csf1r* separates the branches: it is detected in at least 30% of cells in every monocyte-branch cluster except the two clusters assigned to both branches, and in at most 10% in every neutrophil-branch cluster. *S100a8* does not separate them as cleanly, since some monocyte-branch clusters express it too. The two shared clusters are low for both markers, as progenitors are. Two small clusters carrying branch-like marker levels are left in neither branch: cluster 20, which sits towards the basophil, mast and eosinophil lineages, and cluster 23, which sits towards the dendritic cells. After assignment, both branches are intersected with the release’s monocyte–neutrophil trajectory and with the monocyte, neutrophil and undifferentiated cell types. Our neutrophil assignment agrees closely with the release’s neutrophil trajectory (Jaccard 0.87). Every assigned cluster has either that branch’s mature cell type or undifferentiated progenitors as its majority, and the two shared clusters are 99.9% undifferentiated.

Each branch then gets its own pseudotime, diffused over the subgraph of its barcoded cells and binned the same way. The eligibility test at *W* = 10 keeps clones that span at least 10 bins and occupy at least 5 of them, so an eligible clone covers at least half that branch’s pseudotime at five or more distinct times. This gives the *Mo clones*, 441 of 3701, and the *Neu clones*, 373 of 3709, together 690 distinct clones and 14,622 cells. The split for training, validation and test sets is drawn once on that union, with ratio 0.7*/*0.1*/*0.2 into 482, 69 and 139 clones, inducing 10,208, 1458 and 2956 cells. For both tasks, the autoencoder geneGPT of scTNT is pretrained on the 10,208 training cells.

**Fig. S1:**
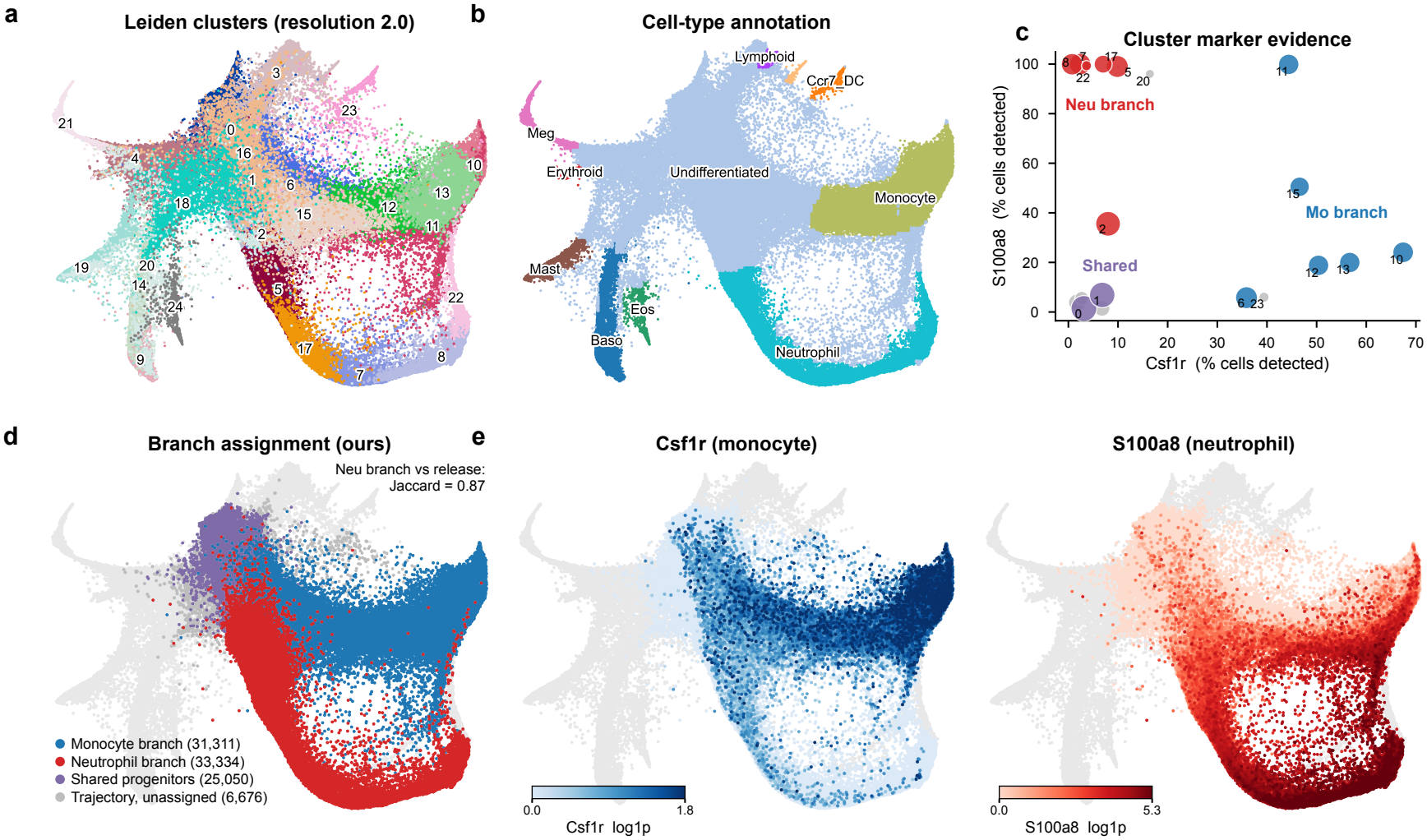
The LARRY monocyte–neutrophil trajectory and its branch assignment. All landscape visualizations show the SPRING embedding. **a**, Leiden clusters at resolution 2.0, labelled in place. **b**, The release’s cell-type annotation. **c**, The evidence for cluster assignment. One point indicates one Leiden cluster with at least 50 cells in the trajectory, placed by the percentage of those cells detecting *Csf1r* and *S100a8*, sized by their number and coloured by the branch the cluster was assigned to. **d**, Our branch assignment, the clusters shared by both, and the trajectory cells left unassigned, with the Jaccard index of our neutrophil branch against the release’s neutrophil trajectory. **e**, The two markers guiding the assignment, *Csf1r* and *S100a8*.

The within-monocyte task inherits the Mo clones of this split, 302 training clones, and trains under the monocyte-branch pseudotime. LARRY reports that monocytes “segregate by proportions of Neu and DC sisters” [1] and thus separate into Neu-like and DC-like monocytes. Here we reproduce that Neu/DC-like label. Each monocyte takes a raw score, the fraction of its clone’s non-monocyte cells that are neutrophils minus the fraction that are dendritic cells, and zero when it has no barcode or no clonal relative in either fate. We smooth this score over the monocyte-only neighbour subgraph for ten rounds of the same update at *γ* = 0.1, the value LARRY [1] uses, then split the monocytes at the median of the smoothed score into Neu-like above it and DC-like at or below. These are the two monocyte classes the within-monocyte task predicts and scores against (Section 3.6).

The monocyte–neutrophil task came second and needs one pseudotime shared by both branches, since a progenitor lying in both branches otherwise carries two pseudotimes. We therefore diffuse a third pseudotime over the union of the two branches and bin it identically. It agrees closely with the branch pseudotimes on their own branches, at Spearman 0.997 against the monocyte branch and 0.998 against the neutrophil branch. Fig. S2 shows the three LARRY pseudotimes this yields.

Re-applying the same clone filter under this shared pseudotime, we keep 403 of the 441 Mo clones and 213 of the 373 Neu clones (in total 535 of the 690). The monocyte–neutrophil task therefore trains on the 371 of the 535 that fall in the training split. The two tasks share the split, the gene panel and the pretrained geneGPT (Supplementary Note S5), and differ in their pseudotime and their clone set.

#### CellTag clones

CellTag runs the between-branch task only, so a single pseudotime over all cells suffices and no branch assignment is needed. Clones are the release’s CellTag signature groups relabelled to contiguous identifiers, one clone per cell and 1451 in total. The same rule at *W* = 5 asks for a span of at least 5 bins and at least 3 occupied, keeping 621 of 1451 clones, and we split those 0.6*/*0.1*/*0.3 into 372, 62 and 187 clones, inducing 10,049, 1035 and 6001 cells. LARRY’s 0.7*/*0.1*/*0.2 would leave too few evaluable test clones here: only 27% of CellTag’s test clones enter the evaluation cohort against 50% of LARRY’s, since a CellTag clone must supply both uncommitted cells by day 12 and committed cells to define its ground truth.

**Fig. S2:**
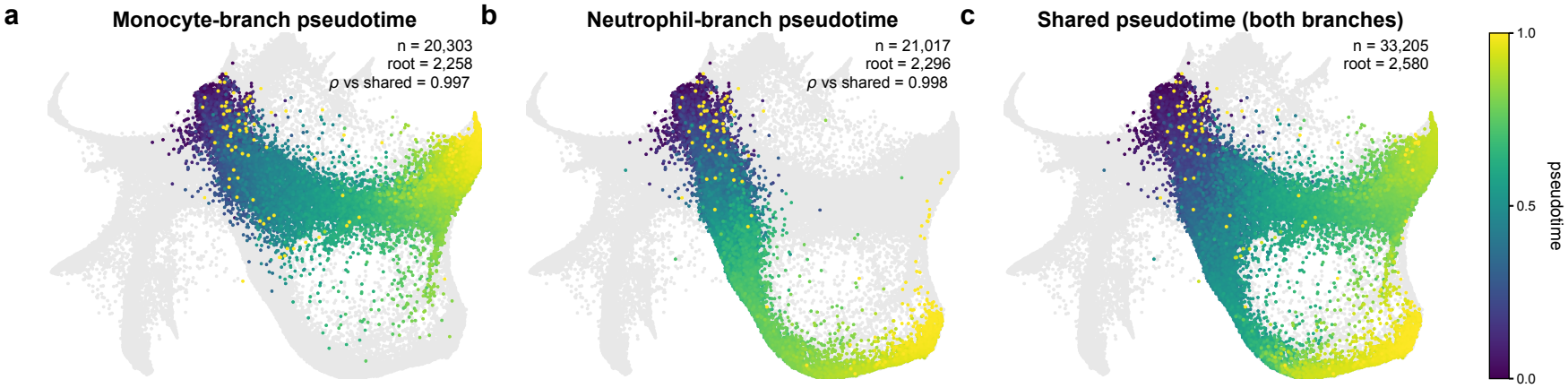
Graph-diffusion pseudotime on the LARRY monocyte–neutrophil trajectory. The monocyte-branch, neutrophil-branch and shared pseudotimes, each obtained by diffusing a day-2 undifferentiated root indicator over the neighbour graph restricted to that cell set for 300 rounds and rank-transforming the result. Cells outside each pseudotime’s own cell set are grey.

#### Gene panel

The panel holds *G* = 2000 genes, is assembled on the training split in three stages, and is then applied to the validation and test splits. First, curated state genes are forced in, 15 for LARRY and 18 for CellTag. LARRY’s are myeloid transcription factors (*Spi1, Irf8, Klf4, Gfi1, Cebpa*), monocyte and neutrophil markers (*Csf1r, Ccr2, Elane, Mpo, S100a8*), and *Flt3, Cd74, Bcl11a, Ighm* and *Pou2f2*, which LARRY labels in its DC-like versus Neu-like comparison [1]. CellTag’s are the iEP conversion and endoderm transcription factors (*Hnf4a, Foxa1, Foxa2, Sox17, Gata4, Nr5a2*) [39–41], iEP epithelial markers (*Cdh1, Apoa1, Spint2, Krt8, Krt18, Cldn3*), canonical fibroblast markers of the dead-end state (*Acta2, Tagln, Col1a1, Postn, Thy1*), and the driver *Mettl7a1*, following the dataset’s own analysis [2]. Second, transcription factors are added until their number reaches 200: the CollecTRI [30] factors already among the top 2000 highly variable genes go in first (150 for LARRY, 161 for CellTag), followed by the remaining CollecTRI factors detected in at least 3% of cells (394 and 530 candidates) in order of CollecTRI target overlap, defined below. Third, the panel is filled to 2000 with the top-ranked highly variable genes that are not transcription factors. Every panel therefore holds 200 transcription factors and 1800 other genes. Highly variable genes are ranked by normalized dispersion on a new 10^4^-normalized, log(1 + *x*) version of the expression. The re-normalization is applied as the scGPT vocabulary restriction removes a share of each cell’s total count which differs from cell to cell.

Detection fractions are counted as the fraction of cells with a non-zero value for that gene, which is invariant to library-size normalization. The CollecTRI target overlap of a factor is the number of its CollecTRI targets that fall inside the candidate space of the original top 2000 highly variable genes and the curated genes, with a target that is itself a curated gene counted twice, so that factors regulating the curated set rank higher. Ties in the transcription-factor ranking are broken by normalized dispersion, then by mean expression.

#### Expression binning

Following scGPT [26], each non-zero gene expression is discretized into 50 bins by rank within that cell, plus one dedicated zero bin, giving values 0 to 50. Because the transform is a per-cell rank, the binned profile **x** is invariant to library-size normalization, and this is the only expression representation scTNT reads. In scGPT’s implementation ties are broken at random, so binning is seeded.

### S2 Context-window ablation

To isolate the contribution of having a context of cell history to the modelling of single-cell sequences within clones, we retrained scTNT on the monocyte–neutrophil task with the window reduced to a single context cell (*W* = 2) and compared it with the full window (*W* = 10), five seeds each (Fig. S3).

From a single cell, the model trained with *W* = 2 predicts fate no better than the model trained with *W* = 10 (median Pearson *r* = 0.431 against 0.455). Read out with history, the *W* = 10 model is ahead of *W* = 2 (median *r* = 0.507 against 0.431), and the difference is significant (two-sided Welch’s *t*-test, *p <* 0.001). The gain from conditioning on history therefore does not reduce to the training regime.

**Fig. S3:**
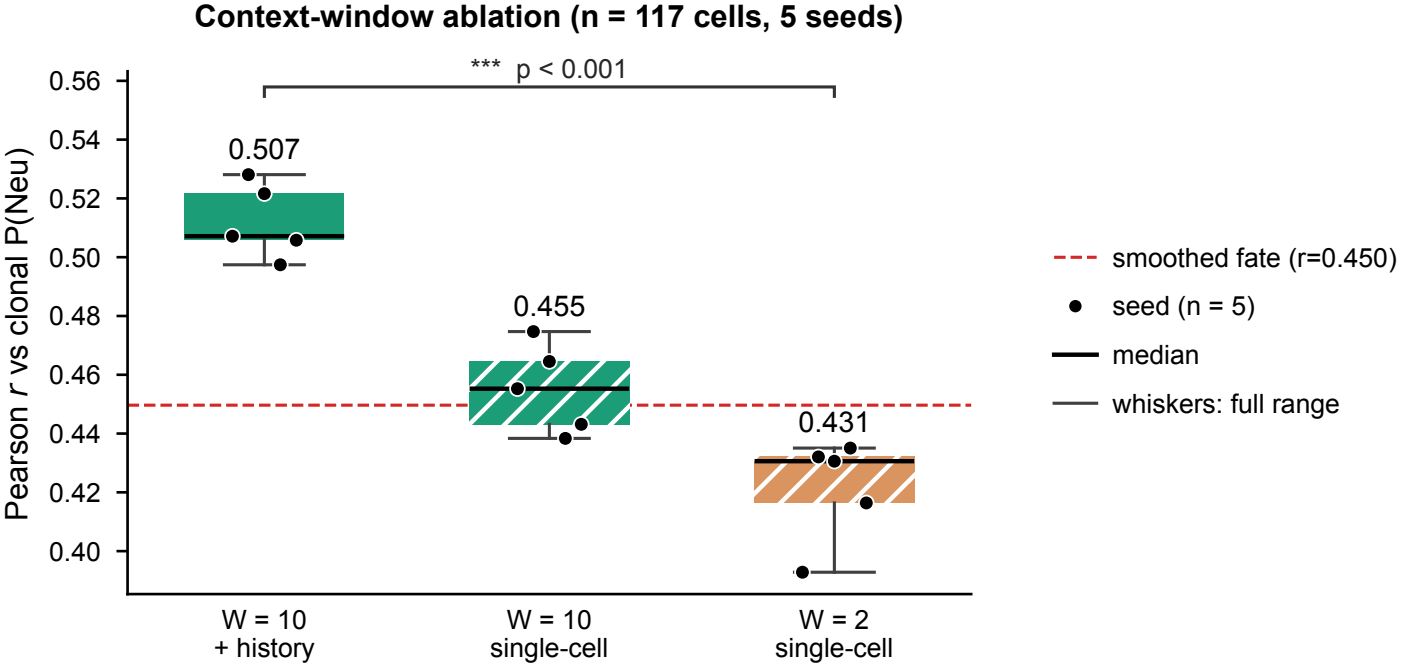
Context-window ablation on the monocyte–neutrophil task. scTNT retrained with a context window of *W* = 2 (one context cell) against *W* = 10 (nine context cells), five seeds each, scored per cell against the clonal neutrophil probability (*n* = 117 cells). Boxes give the first quartile, median and third quartile across seeds, whiskers span the full range, and points the individual seeds. Dashed line represents the state-smoothed clonal fate (*r* = 0.450). The bracket indicates Welch’s *t*-test between models.

### S3 History availability across datasets

While the context-window size of scTNT caps how much history a forecast can use, it still depends heavily on the clone size and how many clonemates precede the cell in pseudotime, especially for the cohort of early cells evaluated. Across the two datasets, the evaluation cohorts differ sharply in this respect (Table S2). In LARRY the evaluation cells are day-2 progenitors, the earliest sampled timepoint, and their clones are small, whereas in CellTag the clones are larger. Restricted to the cells that carry history, the with-history improvement is larger in both datasets, and over the full cohort it tracks how much history each dataset makes available.

**Table S2:** History availability and the with-history improvement across the two between-branch cohorts. A cell carries reconstructable history when it is not at the highest pseudotime bin and at least one clonemate sits at a lower pseudotime bin. A cell without history keeps its single-cell forecast. *With history* counts the cells meeting this condition, with their proportion of the *full cohort. Pearson r* is the per-cell correlation between the forecast fate probability (neutrophil for LARRY, reprogramming for CellTag) and the clonal ground truth. It is reported twice, over the *full cohort* and over the cells *with history*, and each pair reads single cell *→* with history on that same set of cells. Each *r* is the median across five training seeds.

|  | Number of cells |  |  | Pearson *r* improvement |  |
|---|---|---|---|---|---|
| Dataset | Full cohort | With history | Largest clone | Full cohort | With history |
| LARRY | 117 | 28 (24%) | 5 | 0.46 → 0.51 | 0.33 → 0.53 |
| CellTag | 408 | 345 (85%) | 87 | 0.34 → 0.52 | 0.33 → 0.52 |

### S4 Smoothing neighbourhood size

The state-smoothed clonal fate reads fate with a distance-weighted *k*-nearest-neighbour smoother at a fixed *k* = 25, the neighbourhood the fate readout itself uses and the same value on both datasets. Here we sweep its value to show how its performance depends on that choice (Table S3). In LARRY, the state-smoothed clonal fate peaks at *k* = 25 (*r* = 0.45), and scTNT is level with it from a single cell (*r* = 0.46) and above it with history (0.51). In CellTag, where dead-end clones are rare (23 of 161 reference clones), a large neighbourhood averages the minority away, so it instead peaks at a smaller *k* (*r* = 0.26 at *k* = 5 against 0.23 at *k* = 25) while scTNT (*r* = 0.34) exceeds it at every *k*.

**Table S3:** State-smoothed clonal fate against *k*-nearest-neighbour size. Leave-clone-out *k*-nearest-neighbour smoother over the concatenated splits (Section 3.6), swept over *k*, and scored on the same cells as every method: the 117 forecastable progenitors for haematopoiesis and all 408 cells for reprogramming. The benchmark reports the fixed *k* = 25 (bold).

| *k* | 5 | 10 | **25** | 50 | 100 | 200 |
|---|---|---|---|---|---|---|
| LARRY (haematopoiesis) | 0.37 | 0.41 | **0.45** | 0.38 | 0.42 | 0.36 |
| CellTag (reprogramming) | 0.26 | 0.23 | **0.23** | 0.21 | 0.19 | 0.18 |

### S5 scTNT configuration

Table S4 lists every setting scTNT was trained and evaluated at. Training runs in two stages: geneGPT is pretrained per dataset in stage 1 and then frozen, and stage 2 optimizes only cellGPT and the MoG head (Section 3.4). Every setting is shared except the context window *W*, which is chosen per dataset. On CellTag *W* = 5 gives four context cells against nine on LARRY, because a CellTag clone occupies a median of five pseudotime bins against eight, and a longer window would be padding for most clones.

### S6 Related works

Table S5 compares scTNT with the related works discussed in the Introduction.

WOT, PBA, CellRank and Palantir are transductive, so their outputs are defined only for the observed cells. WOT assigns each cell a distribution over the cells observed at a later timepoint, and is able to interpolate the population distribution at held-out timepoints. PBA, CellRank and Palantir model one-step transitions between neighbouring observed cells, without a time scale, and read fate as absorption into terminal states. PRESCIENT, scNODE and scTNT are inductive and forecast future cell states: PRESCIENT samples them from a learned diffusion process, scNODE integrates a deterministic ordinary differential equation (ODE) from an initial state sampled by its variational autoencoder (VAE) encoder, and scTNT predicts a mixture of Gaussians.

CoSpar, Deep Lineage and DestinyNet learn from lineage-traced data. CoSpar fits a transition map to the clonal barcodes of the cells it scores, so, like the state-smoothed clonal fate, it reads fate from observed clonal outcomes rather than by forecasting. Deep Lineage and DestinyNet learn fate from labels, the first with a classifier over a clone’s cells across collection days, the second from the relations it predicts between a query cell and labelled reference cells.

**Table S4:** scTNT configuration. Settings for both stages and for the attribution surrogate. geneGPT is frozen after stage 1, so its optimizer settings apply to pretraining only.

| Setting | Value |
|---|---|
| **Stage 1: geneGPT** |  |
| Transformer layers, attention heads | 2, 2 |
| Latent dimension *D* | 64 |
| Feed-forward dimension | 64 |
| Dropout | 0.2 |
| Masking ratio | 0.4 |
| Pretraining learning rate, epochs | 10<sup>−3</sup>, 1000 |
| Pretraining batch size | 32 |
| Optimizer, learning-rate schedule | Adam, cosine annealing |
| Mixed precision | enabled |
| **Stage 2: cellGPT, MoG head** |  |
| Transformer layers, attention heads | 2, 2 |
| Embedding dimension | 64, matching geneGPT |
| Attention | causal, rotary positions keyed to pseudotime |
| Final layer normalization | none, for identity initialization |
| Context window *W* | 10 haematopoiesis, 5 reprogramming |
| Dropout | 0.3 |
| MoG components *K* | 2 |
| MoG hidden dimension | 256 |
| MoG variance decay *λ* | 0.1 |
| Gene-space loss weight *β* | 0.1 |
| Predecessor-sampler temperature *ε* | 0.05 |
| Optimizer | AdamW |
| Learning rate, weight decay | 10<sup>−4</sup>, 10<sup>−3</sup> |
| Batch size, epoch cap | 128, 10<sup>4</sup> |
| Learning-rate schedule | cosine annealing with warm restarts, *T*<sub>0</sub> = 1000 |
| Gradient clipping | 1.0, by norm |
| Validation smoothing | exponential moving average, *α* = 0.98 |
| Early stopping | one cycle without improvement in smoothed validation ℒ |
| Checkpoint selection | minimum smoothed validation loss |
| Seeds | {42, 0, 1, 2, 3} |
| **Attribution surrogate** |  |
| Classifier | logistic regression on the reference latents |
| Regularization | ℓ<sub>2</sub>, *C* = 1 |
| Class weights | balanced |
| Solver, maximum iterations | lbfgs, 2000 |

**Table S5:** Related works compared. A ✓ marks a property the method has, a *×* one it lacks, and a (✓) one it has in part. Columns with words state whether lineage data and RNA velocity are required, optional or not used (–), and whether dynamics run along pseudotime, collection time or a single snapshot.

| Method | Inductive | Lineage data | Labels in training | Fate from state forecast | Future-state distribution | History as input | Forecast at a chosen time | RNA velocity | Time axis | Benchmarked |
|---|---|---|---|---|---|---|---|---|---|---|
| scTNT (this work) | ✓ | optional | × | ✓ | ✓ | ✓ | ✓ | optional | pseudotime | ✓ |
| WOT [14] | × | – | × | × | ✓ | × | (✓) | – | collection time | ✓ |
| PBA [11] | × | – | × | × | × | × | × | – | snapshot | ✓ |
| PRESCIENT [16] | ✓ | growth weights | × | ✓ | ✓ | × | ✓ | – | collection time | ✓ |
| scNODE [17] | ✓ | – | × | ✓ | (✓) | × | ✓ | – | collection time | ✓ |
| DestinyNet [24] | ✓ | required | ✓ | × | × | × | × | – | collection time | ✓ |
| Deep Lineage [23] | ✓ | required | ✓ | × | × | ✓ | × | – | collection time | ✓ |
| CellRank [20, 42] | × | – | × | × | × | × | × | optional | multiple axes | ✓ |
| Palantir [15] | × | – | × | × | × | × | × | – | pseudotime | × |
| CoSpar [22] | × | optional | × | × | ✓ | × | × | – | collection time | × |

### S7 Baseline configurations

Each baseline runs at its authors’ or its package’s published settings. Table S6 lists the configuration of every baseline in the monocyte–neutrophil bifurcation task (Section 3.6). All methods are scored on the same 117 forecastable day-2 progenitors against the same clonal ground truth *p*. scTNT, PRESCIENT and scNODE read fate through the same distance-weighted *k*-nearest-neighbour procedure (*k* = 25 in a 50-dimensional principal-component space), each in its own reconstruction space. These are the MVC decoder reconstruction of binned expression for scTNT, the VAE reconstruction of log-normalized expression for scNODE, and for PRESCIENT the rank-50 linear reconstruction implied by its principal-component projection. These reconstruction spaces cannot be pooled into one, as geneGPT consumes binned expression while the two inductive population baselines consume log-normalized values, so we hold the readout procedure fixed and apply it within each. The classifier is soft for scTNT and scNODE and a hard Monte Carlo fraction for PRESCIENT, its native readout over many simulated trajectories.

PRESCIENT’s network follows the authors’ clonal-fate-bias protocol for this dataset, two layers of 400 units rather than the package defaults of one layer and 500 units, and its learning rate is the one setting they tune per dataset, 0.005 being their published value here. We train both of their growth variants and report the stronger, which on this cohort is indistinguishable from the other (uniform median *r* = 0.31, range 0.23–0.38; KEGG median *r* = 0.30, range 0.26–0.35).

PRESCIENT’s fate is read with the shared *k*-nearest-neighbour classifier rather than the authors’ approximate-nearest-neighbour classifier, so that every inductive population method shares one readout. scNODE tunes its architecture per dataset, and here we take the interpolation regime for the authors’ reprogramming benchmark [14]. Generalizing seen trajectories to unseen ones is a form of interpolation, so this is the closest published regime to the one we evaluate.

DestinyNet runs in the authors’ released configuration, at the settings of their paper. The training pairs come from the training clones only. Every undifferentiated training cell is paired with every monocyte or neutrophil clonemate from a later day, labelled by the clonemate’s type, and with five random later cells of other clones as no-relation pairs, following their protocol. At readout each evaluation cell is paired with every labelled monocyte and neutrophil of the training set, the predicted relation of each pair is counted, no-relation votes are dropped, and the neutrophil probability is the share of neutrophil votes among neutrophil and monocyte votes. Their protocol pairs each evaluation cell with the later cells of the held-out clones’ pairs instead; it gives the same numbers within seed variation (Table S7).

Deep Lineage is trained with the authors’ code and settings. Its autoencoder is fitted on the training cells and its series are built within the training clones, labelled by the fate of the day-6 cell. Fate is the neutrophil probability of its classifier at the earliest window, which reads the day-2 cells alone.

For the reprogramming task (Section 1.3), all methods are scored on the same 408 uncommitted cells of days 6 to 12 against the clonal reprogramming probability *p*. scTNT, PRESCIENT and scNODE are read through the same distance-weighted *k*-nearest-neighbour classifier (*k* = 25, PCA-50), each in its own reconstruction space, fitted on committed reprogrammed and dead-end cells. Every baseline reads library-normalized, log-transformed expression, as on haematopoiesis. WOT, PBA, scNODE, DestinyNet and Deep Lineage run at the settings of Table S6 with only data-specific changes.

WOT transports between the six day marginals from day 6 to day 28, with the terminal sets defined at day 28. PBA draws its source from cells at day 9 or earlier and its absorbing sinks from all committed reprogrammed and dead-end cells. PRESCIENT reuses the same architecture and training schedule, its learning rate carried over from the haematopoietic setting as the authors publish no value for this dataset; its two growth variants again differ negligibly (uniform median *r* = 0.150 and AUROC 0.62 against KEGG’s 0.146 and 0.60), and we report the stronger uniform variant, as on haematopoiesis. DestinyNet’s relation classes become reprogrammed, dead-end, uncommitted and no relation: every uncommitted training cell is paired with its clonemates from a later day, and fate is read as the reprogrammed share of its reprogrammed and dead-end votes against the training set’s reprogrammed and dead-end cells. Their analysis of this system paired cells of days

**Table S6:** Baseline configurations for the monocyte–neutrophil bifurcation task. Seeds are {42, 0, 1, 2, 3} and the reported number is the median across them. WOT and PBA expose no training seed and are run once. 15, 21 and 28 only. Our cohort lies at days 6 to 12, before that window, so we pair the uncommitted cells of every collection day with their later clonemates. Deep Lineage’s series are built within the clones and labelled by their last cell, reprogrammed or dead-end. Its window covers days 6, 9 and 12, where the classifier reads each cohort cell alone on its collection day. A second readout adds one clonemate from each earlier collection day, and scores lower in *r* (Table S8).

| Setting | Value |
|---|---|
| **WOT** [14] |  |
| Timepoints, consecutive marginals | days 2, 4, 6 |
| Entropic regularization *ε* | 0.05 |
| Unbalanced penalties *λ*<sub>1</sub>, *λ*<sub>2</sub> | 1, 50 |
| Growth-rate iterations | 1 |
| Terminal cell sets | day-6 monocytes and neutrophils |
| **PBA** [11] |  |
| Graph neighbours *k* | 10 |
| Principal components | 50, exact solver |
| Diffusion constant *D* | 1.0 |
| Source population | day-2 progenitors |
| Absorbing sinks | all committed monocytes and neutrophils |
| **PRESCIENT** [16] |  |
| Potential network | 2 layers × 400 units, softplus |
| Learning rate | 0.005, scaled by 0.9 every 100 iterations |
| Time step d*t* | 0.1 on day, one bin on pseudotime |
| Noise *σ* | 0.1 |
| *τ* | 10<sup>−6</sup> |
| Gradient clipping | 0.1 |
| Batch fraction | 1/10 |
| Pretraining, training epochs | 500, 2500 |
| Epoch ensemble | 2100, 2200, 2300, 2400, 2500 |
| Principal components | 50 |
| Simulated trajectories per cell | 2000 on the day axis, 1000 on the pseudotime axis |
| Growth variants trained | KEGG cell-cycle and apoptosis weights, and uniform |
| **scNODE** [17] |  |
| Latent dimension | 50 |
| Drift network | [50, 50] |
| Encoder hidden layers, decoder | none, [50, 50] |
| Epochs × iterations | 10 × 100 |
| Pretraining iterations | 200 |
| Learning rate, batch size | 10<sup>−3</sup>, 32 |
| Reconstruction loss | optimal transport |
| Latent coefficient | 1.0 |
| Kullback–Leibler weight | 0 |
| ODE step size d*t* | 0.1 |
| **DestinyNet** [24] |  |
| Encoder | 4 × 100 units, ReLU, embedding 256 |
| Relation classes | monocyte, neutrophil, no relation |
| No-relation pairs per early cell | 5 |
| Loss weights (reconstruction, relation, transition) | 1, 1000, 10 |
| Learning rate, weight decay | 10<sup>−4</sup>, 10<sup>−3</sup> |
| Batch size, epochs | 512, 30 |
| Reference set at readout | training-set monocytes and neutrophils |
| **Deep Lineage** [23] |  |
| Autoencoder | hidden layers [500, 100], latent 75, input dropout 0.2 |
| Autoencoder learning rate, batch size | 10<sup>−3</sup>, 512 |
| Classifier | 2 bidirectional LSTM layers, dropout 0.25 |
| Batch size, class weights | 256, balanced |
| Epochs, early-stopping patience | 300, 20 |

We also refit every population baseline on scTNT’s pseudotime axis (Table S9). PRESCIENT and scNODE then read fate over the same window of pseudotime bins as scTNT, every bin later than the cell’s own, averaging the per-state fate probability across those bins. On this axis PRESCIENT advances one step per bin, so that each interval accumulates the same noise variance, *σ*^2^, as a day-to-day interval on the day axis. scTNT leads on both tasks on this axis too, *r* = 0.46 against the strongest baseline at 0.22 on haematopoiesis and 0.34 against 0.21 on reprogramming.

**Table S7:** DestinyNet with two types of reference set. Per-cell Pearson *r* against the clonal ground truth and AUROC (neutrophil-fated cells on LARRY, dead-end cells on CellTag), median over seeds {42, 0, 1, 2, 3} with the per-seed range; *n* = 117 and 408 cells. The reference set is either the training set’s committed cells, the same set used by the shared *k*-nearest-neighbour classifier, or, as in the authors’ protocol, the later cells of the held-out clones’ pairs.

|  | Neutrophil (LARRY) |  | Reprogramming (CellTag) |  |
| Reference set | *r* | AUROC | *r* | AUROC |
|---|---|---|---|---|
| Training committed cells | 0.37 (0.31–0.38) | 0.74 (0.68–0.76) | 0.31 (0.27–0.33) | 0.76 (0.75–0.78) |
| Held-out pairs’ later cells | 0.37 (0.30–0.38) | 0.74 (0.69–0.76) | 0.30 (0.24–0.33) | 0.76 (0.74–0.79) |

**Table S8:** Deep Lineage with two readouts on the reprogramming task. Per-cell Pearson r against the clonal ground truth and AUROC for dead-end cells, median over seeds {42, 0, 1, 2, 3} with the per-seed range; n = 408 cells.

| Readout | *r* | AUROC |
|---|---|---|
| Single cell | 0.39 (0.26–0.42) | 0.80 (0.75–0.83) |
| With earlier clonemates | 0.27 (0.25–0.30) | 0.78 (0.77–0.82) |

**Table S9:** Baseline fate prediction on the pseudotime axis. Per-cell Pearson *r* against the clonal ground truth. PRESCIENT and scNODE read fate over the same window of pseudotime bins as scTNT. WOT and PBA use their pseudotime-binned transport and committor. Values are the median over seeds {42, 0, 1, 2, 3} where a method is stochastic.

| Method | Neutrophil (LARRY) | Reprogramming (CellTag) |
|---|---|---|
| scTNT | 0.46 | 0.34 |
| scTNT + history | 0.51 | 0.52 |
| WOT | 0.19 | 0.20 |
| PBA | 0.16 | 0.21 |
| PRESCIENT | 0.22 | 0.16 |
| scNODE | 0.09 | 0.19 |

### S8 CellRank on cell fate prediction

CellRank predicts cell fate with a random walk on a cell graph, directed by RNA velocity or by pseudotime, and reads fate as the probability of reaching one terminal set before the other [20]. Like WOT and PBA, it is transductive: a cell can be scored only if it is a node of the cell graph. We therefore run it on the same cells as PBA, 2956 on haematopoiesis and 6001 on reprogramming, which include the evaluation cells and the later cells of their clones. As terminal sets we use the same sets as PBA’s absorbing sinks: all committed monocytes and neutrophils on haematopoiesis, and all committed reprogrammed and dead-end cells on reprogramming. Each evaluation cell is scored by its probability of absorption into the neutrophil or the reprogrammed set.

On both tasks we build a 30-neighbour graph on 30 principal components of the gene expression, and by default direct the walk with CellRank’s pseudotime kernel, which biases steps towards later pseudotime. The kernel reads the continuous pseudotime from which the pseudotime bins of scTNT are obtained. On reprogramming we additionally run the velocity kernel, which directs the walk by RNA velocity and is the mode CellRank’s authors applied to this system [20]. As in their analysis, we compute RNA velocities with scVelo’s dynamical model [19], and the walk’s transitions are a weighted average of the velocity kernel (0.8) and an undirected nearest-neighbour kernel (0.2). The velocity kernel uses CellRank’s stochastic model, which propagates velocity uncertainty into the random walk [20].

RNA velocity inference needs unspliced counts, which neither the LARRY release nor the scLTdb CellTag release carries. CellRank provides no release with unspliced counts for LARRY, so on haematopoiesis we run only the pseudotime kernel. For reprogramming we take spliced and unspliced counts from CellRank’s CellTag release, which contains 104,679 cells [2, 20]. We find our cells in this release by their 10x cell barcodes. The scLTdb release keeps no cell barcodes, so we recover them from the CellTag authors’ count matrix in the Gene Expression Omnibus (accession GSE99915) [2]. After undoing the scLTdb release’s per-cell normalization, each of its 18,803 cells has the same counts as exactly one cell in that matrix, whose barcode is then assigned to it. All 18,803 barcodes are found in CellRank’s release, with the same collection day and CellTag clone labels.

On both fate prediction tasks, CellRank falls within the range of the population methods (Table S10). On reprogramming the two kernels tie, so on our cohort directing the walk by RNA velocity rather than pseudotime does not improve the result. To see why, we compare each velocity step with an undirected step to the same neighbours (Fig. S4c). The velocity step reaches further along pseudotime than the undirected step for 38% of evaluation cells, against 82% of uncommitted cells at day 21. For these early cells, RNA velocity therefore adds no forward direction to the walk.

**Table S10:**
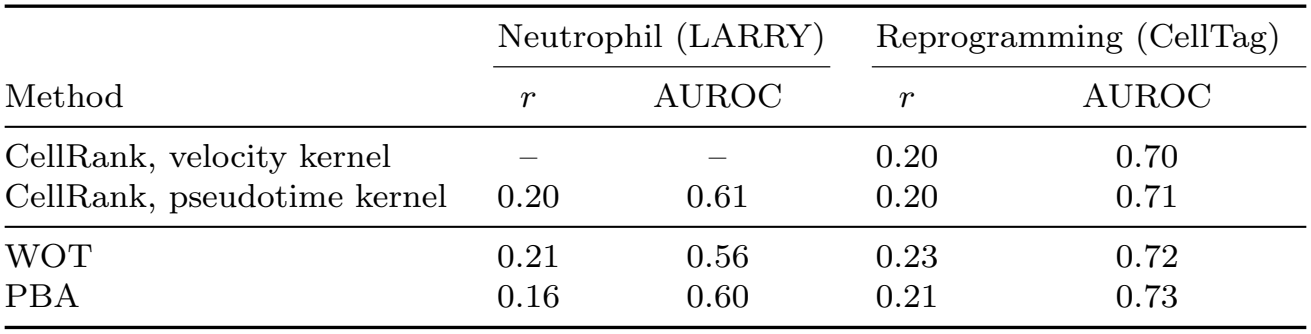
CellRank fate prediction. Per-cell Pearson *r* against the clonal ground truth, and AUROC for detecting neutrophil-fated cells on haematopoiesis or dead-end cells on reprogramming, on the cohorts of the main benchmarks (*n* = 117 and *n* = 408). CellRank is run once, transductively with the same terminal sets as PBA.

**Fig. S4:**
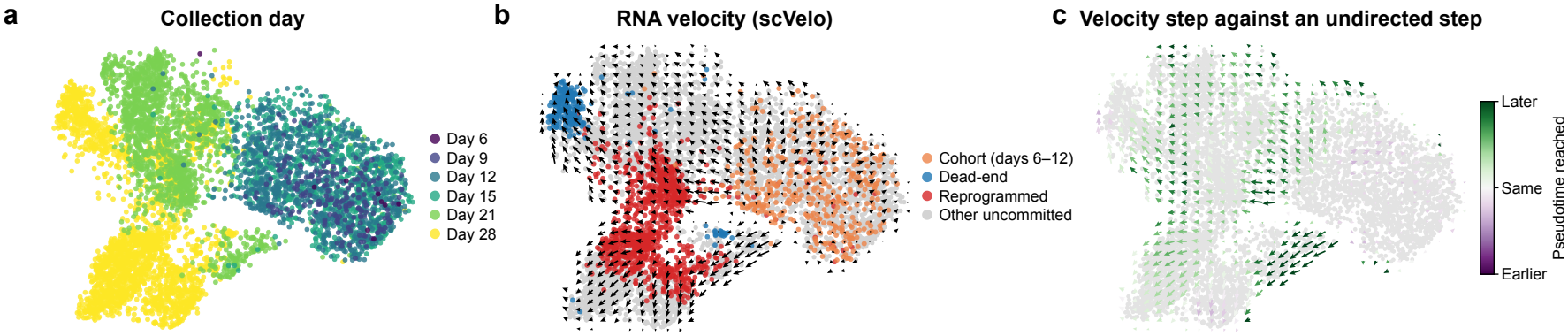
RNA velocity on reprogramming. **a**, The 6001 cells on the UMAP embedding of Fig. 3a, coloured by collection day. **b**, RNA velocity projected onto the same embedding and averaged on a grid, with the evaluation cohort (days 6 to 12, *n* = 408), the committed reprogrammed cells and the dead-end cells marked. **c**, The arrows of **b**, coloured by how much further along pseudotime one velocity step reaches than an undirected step to the same neighbours (green: later; purple: earlier).

### S9 Rotary encoding under uneven pseudotime spacing

A sequence is assembled from observed cells, which do not fall at even pseudotime intervals, so consecutive cells in a window are unevenly spaced (Section 3.2). Rotary embeddings were designed for integer token positions, ordinarily within a context window, while here we extend them to real values, including unevenly spaced pseudotime bins. This note records that the encoding of Eq. 2 is exact under that spacing.

Let **Ω** be block diagonal with *d*_*h*_*/*2 blocks

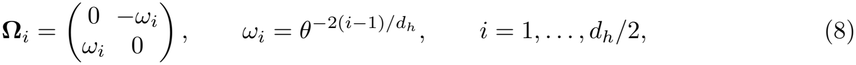

so that **Ω**^⊺^ = *−***Ω** and the rotation of Eq. 2 is *R*_*τ*_ = exp(*τ* **Ω**). Because *σ***Ω** and *τ* **Ω** commute, 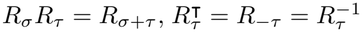 and *R*_0_ = *I*, so {*R*_*τ*_}_*τ*∈ℝ_ is a one-parameter subgroup of *SO*(*d*_*h*_). This is what yields Eq. 3, in which the logit depends on two cells only through *τ*_*n*_ *− τ*_*m*_, and it holds for real *τ* of either sign. Nothing requires the pseudotimes to be integers, evenly spaced, or drawn from a fixed grid.

Furthermore, successive increments telescope. Writing ∆*τ*_*j*_ = *τ*_*j*_ *− τ*_*j−*1_,

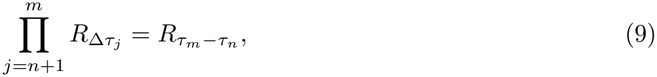

so the encoding of a pair of cells is set by their pseudotime separation alone, and is unchanged by how many cells the clone supplied between them.

## Notes

### Competing Interest Statement

The authors have declared no competing interest.

